# Structural basis of G-quadruplex-stalled replication fork recognition by the AAA+ genome maintenance factor Mgs1

**DOI:** 10.64898/2026.11.30.770372

**Authors:** Sangmin Woo, Gibeom Park, Min Ju Shon, Ji-Joon Song, Carol Cho

**Author notes:** These authors contributed equally (Sangmin Woo, Gibeom Park).

## Abstract

Mgs1, the yeast homolog of human WRNIP1, is a AAA+ ATPase involved in genome stability maintenance. Previous studies suggest that Mgs1/WRNIP1 protects and restarts replication forks stalled by DNA damage or barriers such as G-quadruplexes (G4s). However, the structural basis underlying these roles remains unknown. Here, we present cryo-EM structures of Mgs1 bound to G4-containing primer/template DNA (G4 p/T DNA). In the ATPγS state, Mgs1 assembles into a tetramer comprising a collar ring stacked atop a AAA+ spiral. This architecture - reminiscent of RFC-family clamp loaders - creates a central DNA-binding chamber in which the AAA+ spiral engages duplex DNA and the collar caps the primer 3’-end, thereby specifically recognizing primer/template junctions independently of G4 position or base identity. Interestingly, within the DNA-binding chamber, the collar bends the 5’-template overhang into a surface groove, where G4-constituting guanines are captured in an unstacked configuration. This binding configuration, together with magnetic tweezers measurements, supports a mechanism in which local DNA engagement promotes G4 unfolding. Further comparison of ATPγS- and ADP-bound structures reveals extensive AAA+ domain remodeling accompanied by changes in DNA-binding affinity and G4 unfolding. Together, these findings provide a structural framework for understanding Mgs1 and reveal a role in primer/template recognition and G4 processing.

## INTRODUCTION

The accurate replication of genetic information is essential to preserve genome stability and ensure proper cellular functions. However, genome stability is continuously challenged by errors in DNA replication as well as DNA damage caused by endogenous or exogenous agents^1,2^. In the absence of proper error-and-lesion repair mechanisms, alterations in genetic information accumulate, leading to genome instability, which results in cellular dysfunction and cell death^3,4^. To prevent genome instability, cells have evolved diverse defense mechanisms including DNA repair systems, cell-cycle checkpoints, and replication stress response pathways^2,5^.

Mgs1, a DNA-dependent AAA+ ATPase in budding yeast, is conserved from bacteria (MgsA/RarA) to humans (WRNIP1), and is involved in the maintenance of genome stability^6–8^. Mgs1 deletion increases chromosomal recombination rates and Mgs1 overexpression causes growth defects under DNA-damaging conditions, suggesting that the cellular level of Mgs1 is critical for cells^6,9^. The role of Mgs1 in genome stability is also supported by its genetic interactions with other genome maintenance factors such as the Top3 topoisomerase and the RecQ-family helicase Sgs1^6,10^. Insights into how Mgs1 promotes genome stability emerge from studies linking it to DNA replication, particularly the DNA lagging strand replication machinery. Mgs1 overexpression causes growth defects in cells harboring mutations in several replication factors including DNA polymerase δ (Pol δ), PCNA, and RPA^11^. Consistent with these genetic interactions, Mgs1 physically interacts with Pol δ and PCNA^9,12^. Mgs1 has also been linked to factors involved in Okazaki fragment maturation, where it increases the nuclease activity of the flap processing enzyme Fen1, and suppresses growth defects caused by mutation of dna2, another nuclease/helicase required for Okazaki fragment processing^13^. In addition to its role in DNA replication, Mgs1 has been implicated in DNA damage tolerance (DDT), a mechanism that allows DNA replication to proceed even when damaged DNA has not been fully repaired^14^. In budding yeast, DDT is mediated by two major pathways - the Rad6/Rad18-dependent translesion synthesis (TLS) pathway and the Rad5-dependent error-free template switching (TS) pathway, whose selection depends on the post-translational modification state of Pol30/PCNA^15^. Mgs1 is associated with both DDT pathways: its loss reduces cell viability in Rad6/Rad18-deficient strains^16^, and triggers a mutagenic recombination salvage pathway that induces genome instability in Rad5-deficient strains^15,17,18^.

The roles of yeast Mgs1 in DNA replication and damage tolerance seem to be evolutionarily conserved in its human homolog, WRNIP1 (WRN helicase-interacting protein 1), which has also been implicated in multiple genome stability pathways. Initially identified as a protein that interacts with WRN helicase^8,19^, WRNIP1 knockout in cells causes reduced survival upon exposure to DNA-damaging agents and increased levels of sister chromatid exchange^20^. Similar to Mgs1, WRNIP1 is also associated with the DNA replication machinery, directly interacting with human Pol δ and regulating DNA replication by stimulating both polymerase activity and initiation frequency^21^. WRNIP1 has also been suggested to participate in DDT by promoting polymerase switching to the translesion synthesis (TLS) polymerase Pol η and by limiting PrimPol-mediated repriming, which can leave single-stranded DNA (ssDNA) gaps behind DNA lesions^22–24^. Beyond replication and damage tolerance, WRNIP1 also plays roles in DNA repair, where loss of WRNIP1 causes G1 cell-cycle arrest and DNA double-strand break (DSB) accumulation in cells deficient in the non-homologous end-joining factor Ku70. WRNIP1 is also recruited to sites of DNA interstrand crosslink (ICL) damage together with FANCD2, a key component of the Fanconi anemia pathway^25,26^.

Collectively, the replication and repair-associated functions of Mgs1/WRNIP1 point to a broader role in responding to replication stress. Indeed, recent studies have linked Mgs1/WRNIP1 to replication stalling, a condition where progression of the DNA replication machinery is slowed or arrested by physical or chemical obstacles^5^. Replication stalling can induce uncoupling between the helicase and polymerase and expose ssDNA to nuclease attack, ultimately leading to severe DNA damage and genome instability^27,28^. To mitigate this effect, Mgs1 supports DNA replication-associated damage responses at stalled forks by preferential binding to Rad6/Rad18-ubiquitylated PCNA, a key marker of replication stalling^9,15^. Human WRNIP1 protects stalled replication forks from MRE11 and SLX4-dependent nucleases which cleave exposed replication intermediates and promote fork restart after replication stalling induced by the DNA-damaging agent hydroxyurea (HU)^29,30^. In addition, WRNIP1 has been implicated in suppressing the formation of R-loops^31,32^ - RNA-DNA hybrid structures that induce transcription-replication conflicts (TRCs) and replication fork stalling. WRNIP1 also limits R-loop- and TRC-associated DNA damage and supports replication restart after transcription-induced fork stalling^33,34^.

More recent studies have identified a specific role of Mgs1/WRNIP1 in the recognition and processing of G-quadruplexes (G4s), DNA secondary structures formed by Hoogsteen base pairing in guanine-rich sequences^35^ that can cause replication stalling and genome instability^35–38^. Consistent with this role, Mgs1/WRNIP1 preferentially binds to G4 structures *in vitro*^39,40^, and is enriched at G4-prone DNA regions *in vivo*^39^. Loss of Mgs1/WRNIP1 increases genome instability at G4-containing DNA loci^39^, and sensitizes cells to PhenDC3, a G4-stabilizing ligand^39,40^. Genetic and physical interactions between Mgs1/WRNIP1 and the G4-resolving helicase Pif1/PIF1 further support a role in G4 metabolism. Mgs1 binding to G4 structures is reduced in the absence of Pif1^39,41^, while WRNIP1 and PIF1 exhibit physical proximity in cells and epistatic effects on genome instability^40^. Additionally, WRNIP1 has recently been reported to promote ATM-dependent stabilization and chromatin association of the G4 helicase FANCJ, linking WRNIP1 to the resolution of R-loop-associated G4 structures^32^.

The function of Mgs1/WRNIP1 at stalled replication forks and G4-containing loci is likely linked to its intrinsic nucleic acid-binding activity. Biochemical studies show that purified Mgs1/WRNIP1 interacts with diverse nucleic acid substrates including ssDNA, primer/template DNA with overhang, forked DNA, and flap-containing DNA^13,42^, many of which stimulate Mgs1/WRNIP1 ATPase activity. However, the reported substrate preferences vary among studies^6,13,21^, and the true physiological substrates of Mgs1/WRNIP1 remain poorly defined. Nevertheless, the observed affinity for nucleic acid structures suggests that Mgs1/WRNIP1 may directly recognize DNA replication intermediates generated during replication stress. The functions of Mgs1/WRNIP1 are also closely related to its domain organization. Mgs1/WRNIP1 comprises an N-terminal ubiquitin-binding zinc finger (UBZ) domain, a AAA+ ATPase domain, and a C-terminal domain^6,20,43,44^. The UBZ domain mediates interactions with ubiquitylated proteins^45,46^, linking Mgs1/WRNIP1 to replication stress pathways. The AAA+ ATPase domain belongs to a structurally conserved family of ATPases that oligomerize to form nucleotide binding pockets at subunit-subunit interfaces, and undergoes conformational changes in response to ATP binding and hydrolysis^47,48^. In Mgs1/WRNIP1, ATP binding or hydrolysis in the AAA+ domain is required for replication fork restart, Fen1 nuclease activation, and compensation for Dna2 deficiency^13,29^. Meanwhile, the C-terminal domain, which is predicted to contain leucine zipper motifs^20^, mediates WRNIP1 oligomerization and early recruitment to sites of DNA damage^44,49^.

Together, these studies establish Mgs1/WRNIP1 as a key genome stability maintenance factor, particularly at sites where DNA replication is challenged by damage and replication-stalling obstacles such as G4s. Despite these functional links, the molecular basis of Mgs1/WRNIP1 function remains poorly understood. In particular, how Mgs1/WRNIP1 recognizes and binds DNA at sites of replication stalling, and how DNA binding is coupled to nucleotide-dependent conformational changes of Mgs1/WRNIP1 remain unclear. In order to address these questions, we determined the cryo-EM structure of Mgs1 in complex with a primer/template DNA containing G4 within the 5’ overhang of the template strand. We show that Mgs1 possesses specific structural adaptations to recognize the primer/template junction, thereby positioning the protein at replication forks. Furthermore, we provide evidence that Mgs1 can unfold G4 structures. These findings provide the first structural view of full-length Mgs1/WRNIP1 and establish a mechanistic framework for understanding the role of Mgs1/WRNIP1 at G4-stalled replication forks.

## RESULTS

### Cryo-EM structure determination of the Mgs1-G4 p/T DNA complex

To understand the molecular basis of Mgs1 function at G4-stalled replication forks, we sought to reconstitute a Mgs1-G4 DNA complex. As a first step, we expressed and purified full-length Mgs1 (Fig. 1a) via an N-terminal 3xFLAG using Sf9 insect cells. During size-exclusion chromatography, Mgs1 eluted at a position significantly larger than expected for the monomer (67 kDa) (Fig. 1b), indicating that apo Mgs1 exists as an oligomer in the absence of nucleotide or DNA substrate. We next designed a primer/template DNA substrate for Mgs1, hereafter referred to as G4 p/T DNA, where a c-Myc promoter-derived parallel G4 was placed in the 5’-overhang of the template strand (Fig. 1c)^29,39^. The presence of a folded G4 structure was confirmed by circular dichroism (CD). The difference spectrum, obtained by subtracting the CD spectra of a control non-G4 DNA (Control p/T DNA) from that of G4 p/T DNA, exhibited the characteristic signature of a parallel G4 structure with a positive peak at 260 nm and a negative peak at 240 nm (Supplementary Figs. 1a and b). We further confirmed the functional interaction between G4 p/T DNA and Mgs1 by showing that DNA stimulated Mgs1 ATPase activity, consistent with previous studies^6,21^ (Supplementary Fig. 1c). We then assembled the Mgs1-G4 p/T DNA complex by incubating purified Mgs1 with G4 p/T DNA at a 1.5:1 molar ratio in the presence of ATPγS and vitrified the complex for cryo-EM. From 5,214 micrographs collected using a Titan Krios microscope equipped with a Falcon 4i camera, we obtained a 3D reconstruction of the Mgs1-G4 p/T DNA-ATPγS complex with a global resolution of 2.77 Å (Supplementary Figs. 2, 3 and Supplementary Table 2). Using an AlphaFold3-predicted Mgs1 monomer model as an initial model, we built four copies of Mgs1 into the cryo-EM map. The map was well-resolved for aa 105-587, corresponding to the AAA+ and C-terminal domains of Mgs1, while no density was observed for the Mgs1 N-terminus (aa 1-104), which includes the UBZ domain, likely reflecting the flexibility of the loop connecting the UBZ and AAA+ domains. The DNA density was also well resolved including 12 bp of duplex DNA and the first 3 nucleotides (−1 to −3 nt) of the 5’-template overhang (Supplementary Fig. 3).

**Fig. 1.**
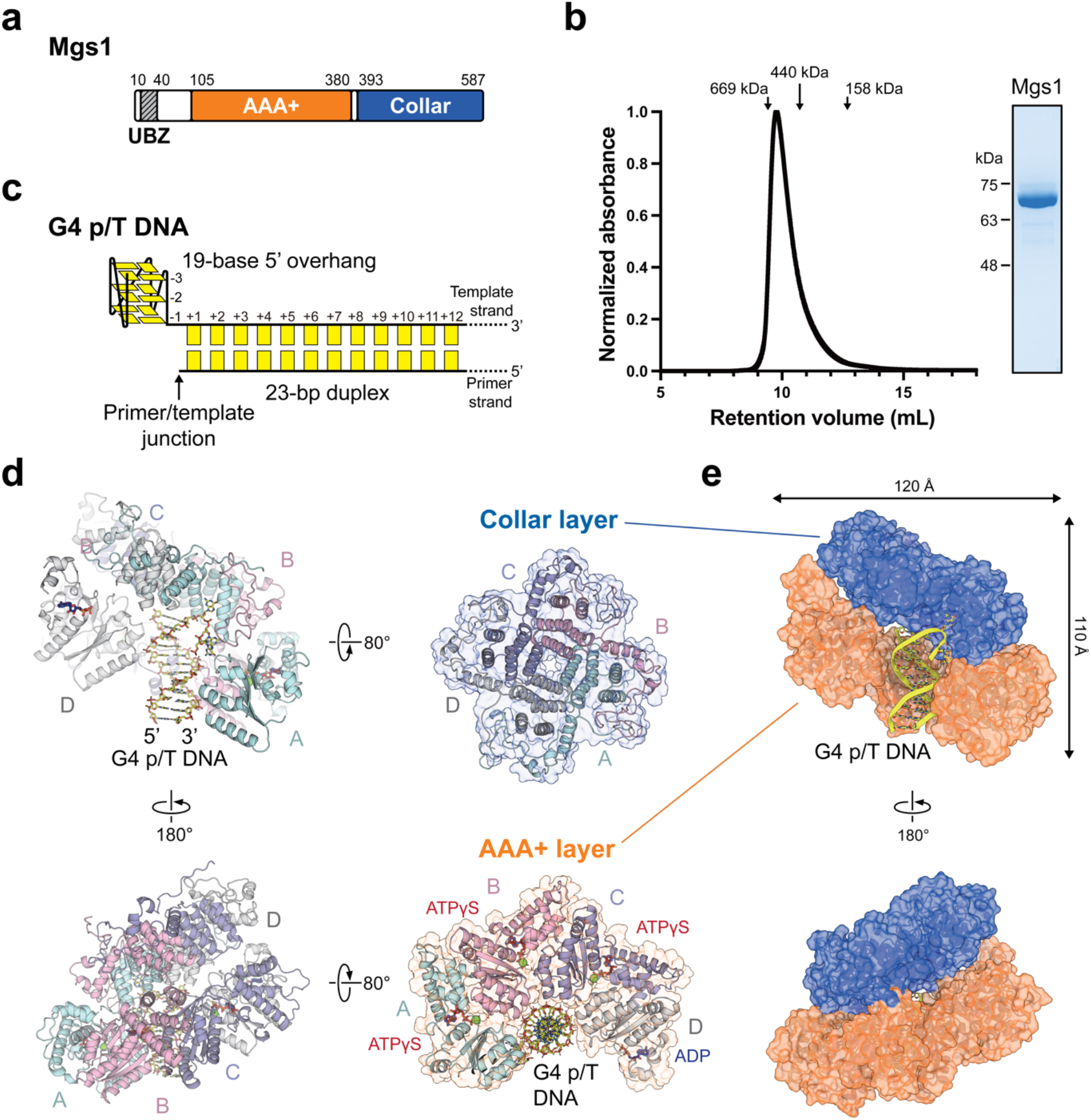
Cryo-EM structure of the Mgs1-G4 p/T DNA-ATPγS complex. **a** Schematic diagram of Mgs1 primary structure with the UBZ (aa 10-40), AAA+ (aa 105-380), and collar (aa 393-587) domains indicated. **b** Purification of oligomeric Mgs1. Size-exclusion chromatography profile and SDS-PAGE of purified Mgs1. **c** Schematic diagram of the G4 p/T DNA substrate used for Mgs1-DNA complex formation comprising a 23 bp duplex with a G4-containing 19 nt 5’-overhang. Nucleotides are numbered relative to the primer/template junction. **d** Atomic structure of the Mgs1-G4 p/T DNA-ATPγS complex with the Mgs1 tetramer colored by subunit (subunit A: cyan, B: pink, C: purple, D:gray), and the G4 p/T DNA colored yellow. Side views are shown in ribbon representation only (left) and the top and bottom views of the structure are shown in ribbon representation and transparent surface envelopes representing two different layers (right). The atomic model of the bottom layer contains 3 ATPγS molecules, 3 magnesium ions and 1 ADP molecule. **e** Structure of the Mgs1-G4 p/T DNA-ATPγS complex colored by domain, highlighting the double-layer architecture and DNA binding cavity of Mgs1. The collar and AAA+ layers are colored blue and orange, respectively, and the G4 p/T DNA is shown in yellow.

### Mgs1 adopts a clamp loader-like, two-layered collar-AAA+ architecture

The cryo-EM structure revealed that Mgs1 forms a tetramer organized into two stacked layers: a closed 4-fold symmetric ring consisting of the C-terminal domains, and an open spiral of four AAA+ domains beneath the C-terminal domains (Figs. 1d and e). This two-layered architecture where a ring stacks atop a spiral resembles that of RFC-family clamp loaders^50,51^. The resemblance extends beyond the overall architecture to the folds of individual subunit and their oligomerization interfaces (Fig. 2a; PDB ID: 7TFL)^51^. Based on the structural similarity to RFC, we therefore refer to the Mgs1 C-terminal domain as the “collar domain”. The collar domain consists of an N-terminal ɑ-helical bundle lobe (α12-α16) and an extended C-terminal lobe (α17-α19) (Figs. 2c and d). Superimposition of a Mgs1 collar domain with the collar domain of the yeast RFC clamp loader (PDB ID: 7TFL) shows that the N-lobe closely matches the RFC fold, while the C-lobe is a distinct structural addition absent in RFC (Fig. 2b). At the oligomeric level, helices α15 and α16 of the N-lobe pack against the helices α14 and α15 of the neighboring subunit N-lobe, forming the core of the collar ring in an interface analogous to that observed in RFC collar assembly (Figs. 2a and c-e). The Mgs1-specific C-lobe provides a further reinforcement of the tetramerization interface, where its α17-α18 loop wraps around the neighboring N-lobe and also links to the neighboring C-terminal tail in a head-to-tail arrangement, providing an additional layer of stabilization beyond that observed in RFC (Fig. 2e). Beneath the collar, the AAA+ domains, each composed of an α/β large domain and an α-helical small domain, oligomerize in a canonical AAA+ ATPase arrangement^52^ in which two neighboring large domains jointly form a nucleotide binding pocket, and the small domain of the neighboring subunit stabilizes their relative positions (Figs. 2c, d and f). All three intersubunit interfaces between neighboring subunits (A/B, B/C, and C/D) are occupied by ATPγS and a magnesium ion, with an arginine finger contributed in trans by the neighboring subunit (Supplementary Fig. 4a). In contrast, subunit D, which lacks an adjacent partner subunit to provide an arginine finger, contains ADP in its nucleotide pocket. Having examined the collar and AAA+ layers separately, we next examined how the two layers are coupled within each subunit. The collar and AAA+ domains of a given subunit adopt nearly identical conformations with RMSD values ranging from 0.34 to 1.27 Å (Supplementary Fig. 4b). In contrast, the linker between the two domains adopts distinct conformations in different subunits, resulting in substantial variation in the relative orientations of the collar and AAA+ domains from subunit to subunit (Supplementary Fig. 4c). This linker flexibility allows the collar ring and the AAA+ spiral to assemble around distinct central axes, generating an offset, two-layered chamber that accommodates the DNA substrate.

**Fig. 2.**
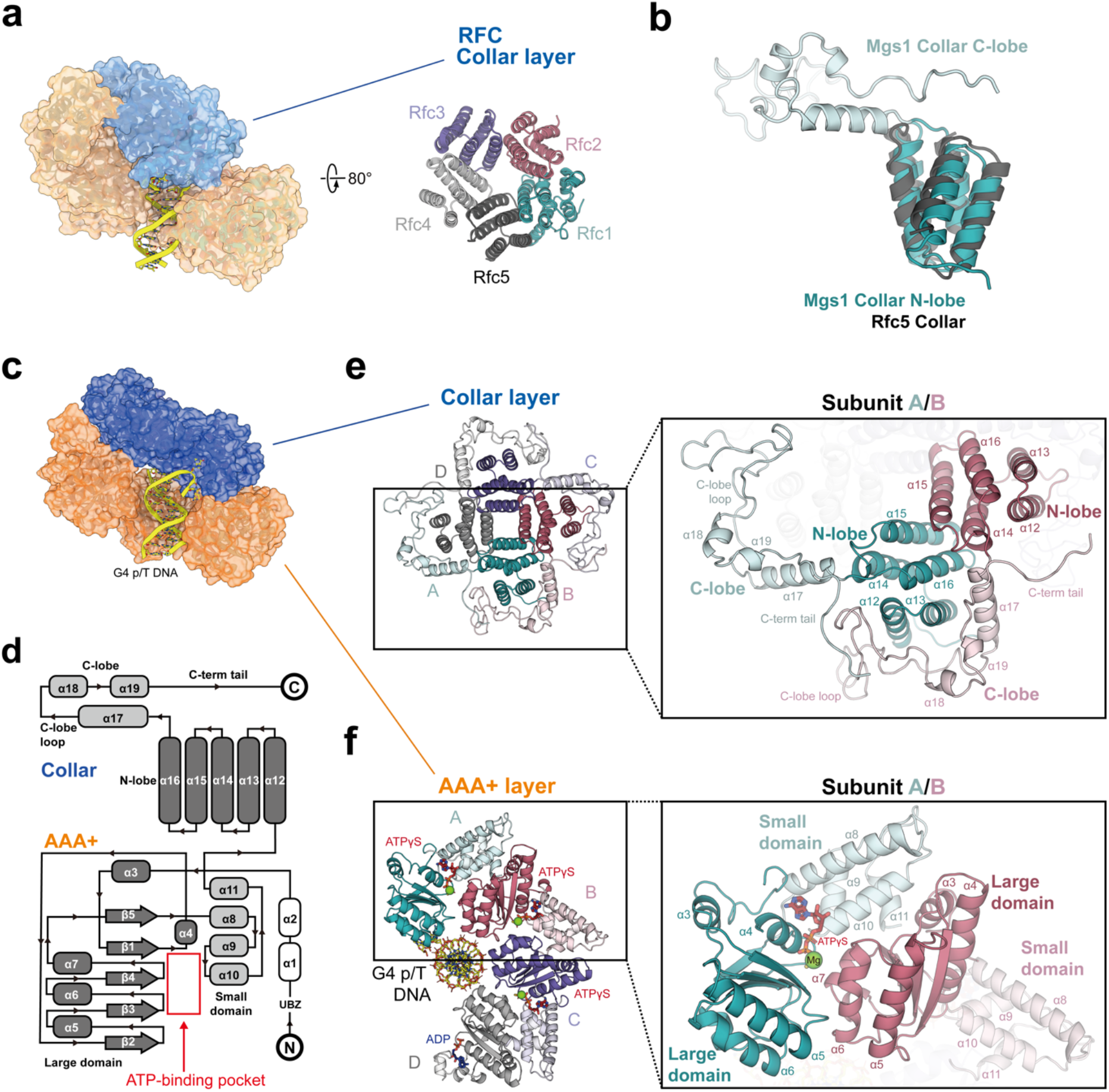
Mgs1 adopts a clamp loader-like, two-layered collar-AAA+ architecture. **a** Overall structure of the RFC-p/T DNA complex (PDB ID: 7TFL), shown as surface representations (left), together with ribbon representations of their collar layers viewed from the top (right). The collar and AAA+ layers are colored blue and orange, respectively, and the DNA substrates are colored yellow. **b** Structural superposition of the Mgs1 and Rfc5 collar domains. The N- and C-lobes of the Mgs1 collar domain are colored cyan and palecyan, respectively, and the Rfc5 collar domain is colored gray. **c** Overall structure of the Mgs1-G4 p/T DNA-ATPγS complex, shown as surface representations (left), together with ribbon representations of their collar layers viewed from the top (right). The collar and AAA+ layers are colored blue and orange, respectively, and the DNA substrates are colored yellow. **d** Topology diagram of Mgs1 showing the collar and AAA+ domains. The α-helices are drawn as cylinders and the β-strands are drawn as arrows. The collar domain N-lobe and the AAA+ large domain are colored dark gray, whereas the collar domain C-lobe and the AAA+ small domain are colored light gray. The ATP-binding pocket is indicated with a red box. **e, f** Oligomerization of the collar (**e**) and AAA+ (**f**) layers (left), with detailed views of the interfaces between adjacent collar and AAA+ domains (right). In both panels, subunits A and B are colored cyan and pink, respectively, and the remaining regions are shown with high transparency.

To determine how DNA influences Mgs1 structure, we next analyzed the cryo-EM structure of Mgs1-ATPγS in the absence of DNA substrate. We collected 5,535 micrographs and reconstituted the cryo-EM map of Mgs1-ATPγS at 3.59 Å resolution (Supplementary Fig. 5 and Supplementary Table 3). The cryo-EM map exhibits 4-fold symmetry and clear density for the collar domains, again indicating that stable Mgs1 tetramerization is mediated by the collar and does not require DNA (Supplementary Fig. 6). However, only weak density for the AAA+ domains was observed in the 2D class averages and 3D reconstituted volumes, suggesting that the AAA+ layer is highly flexible in the absence of DNA and that DNA binding stabilizes its organization (Supplementary Figs. 5 and 6).

### Mgs1 binds G4 p/T DNA through interactions with the junction, ssDNA, and duplex

The double-layered architecture of Mgs1 creates a central DNA-binding chamber that engages G4 p/T DNA through three coordinated interaction surfaces: the primer/template junction, the upstream 5’-template overhang, and the downstream duplex (Fig. 3a). At the primer/template junction, the collar domain sterically blocks the 3’-end (+1 nt) of the primer, while two conserved arginine residues (R435 and R436) contact the phosphate backbone (+1 nt) of the template strand (Fig. 3b). Together, these interactions anchor the DNA and induce a sharp bend in the 5’-single-stranded template overhang, directing it towards a base-binding surface groove formed by the collar and AAA+ domains. This surface groove consists of two adjacent base-binding pockets in subunit A that accommodate the first two (−1 and −2) bases of the template overhang (Fig. 3b). The −1 base-binding pocket formed by the collar domain residues H405, K406, R409, and E443, captures the −1 base, whereas the −2 base-binding pocket captures the −2 base through aromatic ring stacking between F279 and Y398. In addition, N520 from neighboring subunit B interacts with the phosphate group of the −1 nt, further contributing to the binding of the 5’-template overhang within the surface groove. The −3 base remains solvent-exposed, indicating that Mgs1 selectively binds only the first 2 nucleotides beyond the primer/template junction. Whereas the −1 base-binding pocket formed exclusively by residues in the collar domain is present in all subunits, the −2 base-binding pocket formed at the collar/AAA+ interface is observed only in subunit A. This is due to the distant positions of the −2 base-binding pocket forming residues F279 and Y398 in subunits B-D, indicating conformational heterogeneity among different subunits of the tetramer (Supplementary Fig. 4c). Below the junction, the duplex DNA is gripped by the AAA+ layer through electrostatic interactions with the phosphate backbone (Figs. 3a, c and Supplementary Fig. 7a). Conserved lysine and arginine residues (R223, R249, and K252) from the four successive AAA+ domains contact alternating phosphates on both the primer and template strands, forming a spiral staircase that matches the helical rise of duplex DNA (Supplementary Fig. 7a). These interactions provide an extended positively charged surface that tracks the DNA backbone in the central chamber. Remarkably, all the aforementioned residues that contact DNA at the junction, overhang, or duplex are strictly conserved from bacterial MgsA to human WRNIP1, suggesting an evolutionarily conserved mode of DNA recognition.

**Fig. 3.**
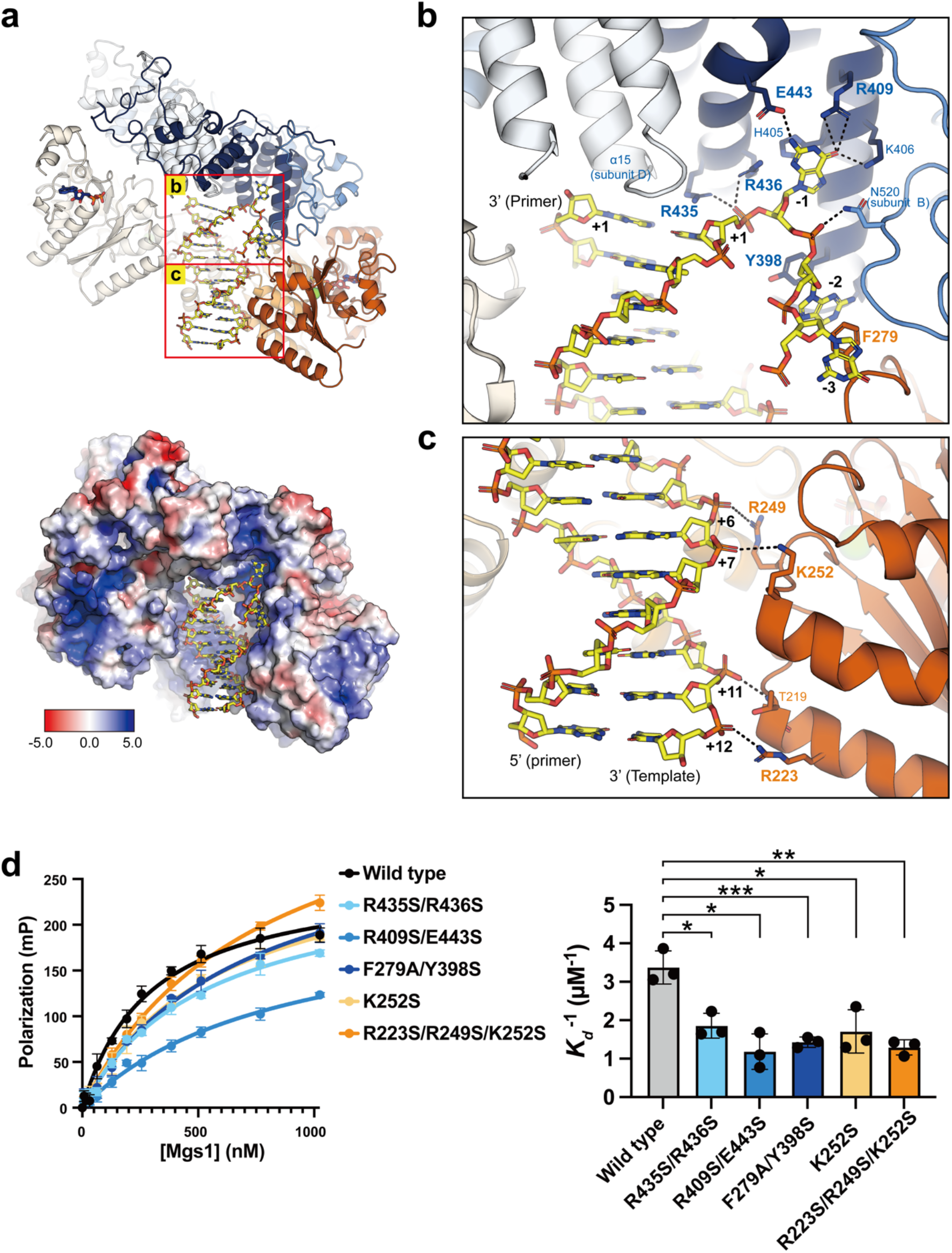
Mgs1 binds G4 p/T DNA through interactions with the primer/template junction, the 5’ overhang, and duplex DNA. **a** Structural overview of Mgs1-G4 p/T DNA interaction. The Mgs1-G4 p/T DNA-ATPγS structure is shown with the Mgs1 collar and AAA+ domains colored in graded shades of blue and orange, respectively, with subunit A shown in the darkest and subunit D in the lightest shade. The regions enlarged in **b** and **c** are indicated by red boxes (top). Electrostatic surface potential map of the Mgs1 tetramer highlighting the positive charge of the DNA binding cavity (bottom). **b, c** Detailed interactions between Mgs1 and G4 p/T DNA at the primer/template junction and the 5’ overhang (**b**) and the duplex DNA (**c**). DNA-interacting residues and the corresponding nucleotide numbers are indicated. Residues selected for mutagenesis are labeled in bold. Dashed lines represent electrostatic interactions. **d** Binding affinities of wild-type Mgs1 and the DNA-interaction Mgs1 mutants for G4 p/T DNA measured by fluorescence polarization. Raw binding curves are shown (left) where error bars indicate ± s.d (n=3). Binding affinities are presented as reciprocal dissociation constants (*K_d_*^-1^) (right), where *: *p* < 0.05, **: *p* < 0.01, and ***: *p* < 0.005.

To test the functional importance of these interfaces, we generated mutants disrupting primer/template junction recognition (R435S/R436S), the −1 (R409S/E443S) and −2 (F279A/Y398S) base-binding pockets, or electrostatic duplex contacts (K252S and R223S/R249S/K252S). All mutants purified as tetramers with yields and purity comparable to wild-type Mgs1 (Supplementary Fig. 7b). However, the DNA-binding affinity, as measured by fluorescence polarization (FP), was reduced two- or three-fold in all mutants, confirming the participation of specific residues in DNA interaction (Fig. 3d). The relatively modest effects of individual mutations likely reflect the broad, multivalent interaction surface between Mgs1 and G4 p/T DNA. Together, these findings demonstrate that Mgs1 binds G4 p/T DNA through a combination of junction capping, overhang bending into the −1 and −2 base-binding pockets, and duplex tracking by the AAA+ spiral. Notably, despite this extensive engagement with the DNA, an intact G4 was not resolved in our structure. Instead, the guanine bases that originally constitute different G-quartet layers of the G4 were captured as unstacked bases within the surface groove of Mgs1, suggesting that Mgs1 binding destabilizes the folded G4 structure. This observation raised the question of whether Mgs1 primarily recognizes the G4 structure, or the primer/template junction with G4 unfolding occurring as a consequence of the junction interaction. We therefore asked whether repositioning the primer/template junction relative to G4 would alter Mgs1 binding.

### Mgs1 specifically recognizes primer/template junctions independent of G4 position

To determine whether Mgs1 binding is dictated by the position of the primer/template junction or the G4, we designed two junction-shifted DNA substrates (Fig. 4a) and examined their binding to Mgs1. In the first substrate (G4 1-nt DNA), the junction was shifted by 1 nt, and the −1 base was changed from guanine to adenine to test the importance of −1 base identity. In the second substrate (G4 4-nt DNA), the junction was shifted by 4 nt with the base identity unchanged, allowing us to assess the effect of G4 position relative to the junction independently of base identity. In addition, we designed a blunt-end dsDNA lacking a ssDNA overhang to examine if the primer/template junction is required for Mgs1 binding. Both junction-shifted DNA substrates exhibited binding affinities comparable to that of G4 p/T DNA, with G4 4-nt DNA showing a modest twofold increase in affinity. In contrast, the affinity of blunt-end dsDNA was significantly decreased (Fig. 4b), confirming the importance of the template overhang for binding of Mgs1 to the double-stranded DNA substrates.

**Fig. 4.**
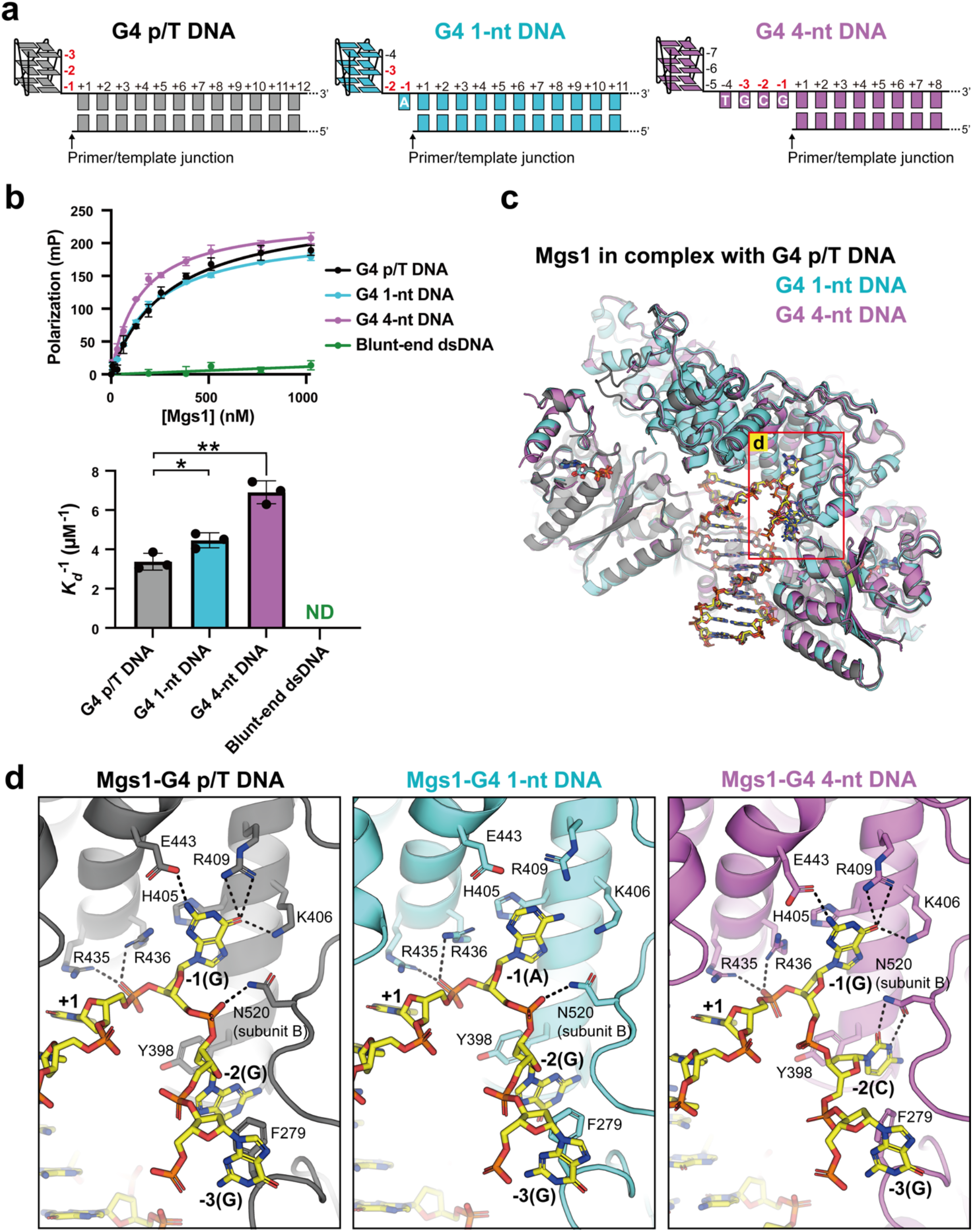
Mgs1 recognizes primer/template junctions independently of G4 position and base identity. **a** Schematic representations of the G4 p/T DNA and the G4 1-nt and 4-nt DNA substrates. Nucleotides are numbered relative to the primer/template junction, with 5’ overhang nucleotides that are visible in the cryo-EM map (−1 to −3 nt) indicated red. **b** Binding affinities of Mgs1 for different junction-shifted DNA substrates. Raw binding curves of fluorescence polarization measurements (top) where error bars indicate ± s.d (n=3). Binding affinities for the indicated DNA substrates presented as reciprocal dissociation constants (*K_d_*^-1^) (bottom) where *: *p* < 0.05, **: *p* < 0.01, and ND = not determined within the tested protein concentration range due to low affinity. **c** Superimposition of the cryo-EM structures of Mgs1-G4 p/T DNA (gray), Mgs1-G4 1-nt DNA (cyan), and Mgs1-G4 4-nt DNA (purple). The DNA substrates from all 3 structures are colored yellow. The red box indicates the region enlarged in **d**. **d** Detailed views of the primer/template junction and the 5’-overhang DNA (−1 to −3 nt) in the Mgs1-G4 p/T DNA (left), Mgs1-G4 1-nt DNA (middle), and Mgs1-G4 4-nt DNA (right) cryo-EM structures. The identity of each base in the 5’ overhang is indicated. Dashed lines represent electrostatic interactions.

To further investigate the molecular details of Mgs1 interaction with the junction-shifted substrates, we determined the structures of Mgs1 in complex with G4 1-nt or 4-nt DNA at resolutions of 2.78 and 2.88 Å, respectively, using the same sample preparation and cryo-EM workflow as for the Mgs1-G4 p/T DNA- ATPγS complex (Fig. 4c, Supplementary Figs. 8, 9 and Supplementary Table 2). Both structures were nearly identical to the original Mgs1-G4 p/T DNA-ATPγS structure (RMSD values of 0.61 and 0.55 Å, respectively), where the primer/template junction was positioned directly beneath the collar cap. For the ssDNA overhang upstream of the junction, the −1 and −2 base-binding pockets likewise accommodated the junction-shifted DNA substrates despite base changes at the −1 pocket (G to A in G4 1-nt DNA) and the −2 pocket (G to C in G4 4-nt DNA) (Fig. 4d). Notably, in the Mgs1-G4 4-nt DNA complex, N520 from subunit B gripped the −2 cytosine base rather than the phosphate group of the −1 nt, suggesting flexibility in how the surface groove accommodates sequence variation within the 5’-template overhang adjacent to the primer/template junction. Given the junction-specific binding of Mgs1, the enhanced binding affinity of G4 4-nt DNA described above may arise from the 4-nt ssDNA gap between the junction and the G4, which could increase the accessibility to the junction and the adjacent ssDNA overhang (Figs. 4a and b). As in the Mgs1-G4 p/T DNA complex, no density corresponding to an intact G4 structure was observed in any of the Mgs1-DNA complexes.

Together, these biochemical and structural results show that Mgs1 recognizes the primer/template junction independently of G4 position and base identity at the −1 and −2 pockets.

### Mgs1 induces G4 unfolding, which is modulated by nucleotide state

The static cryo-EM structures of the Mgs1-G4 DNA complex suggested that the G4 structure was unfolded, but the cryo-EM structures alone could not definitively confirm the presence of an unfolded state. Therefore, we established a single-molecule magnetic-tweezers assay to monitor the folding state of individual G4-containing DNA molecules in real time. The force-bearing construct contained the same c-MYC-derived G4-forming sequence used in the structural studies, positioned adjacent to a 15-nt poly(dT) linker and flanked by double-stranded DNA handles (Fig. 5a and Supplementary Fig. 10). We first characterized the mechanical response of the G4 construct by ramping the applied force from approximately 0.5 to 30 pN and back at 1 pN/s. Force-increasing traces showed abrupt extension steps between the folded and unfolded worm-like-chain reference curves (Supplementary Fig. 11a). Across 53 quality-control-accepted transitions obtained from nine tethers, the median transition force was 20.52 pN and the median extension step was 8.00 nm (Supplementary Figs. 11b and c). These measurements established a discrete mechanical signature consistent with G4 unfolding and identified ∼20 pN as an appropriate force regime for the force-jump assay. We next used a repeated force-jump protocol to monitor G4 folding and unfolding under a defined force history. Each cycle comprised a 30-s incubation at 0.5 pN to permit G4 refolding, a 5 pN reference interval, and a 15 s observation at 20 pN before returning to 0.5 pN (Fig. 5b). Direct unfolding events appeared as persistent positive extension steps during the 20 pN interval; a Gaussian fit yielded a mean step size of 7.73 ± 0.68 nm, based on 96 transitions from four tethers (Fig. 5c). The similar step sizes observed in the force-ramp and force-jump measurements supported assignment of these events to G4 unfolding, as the corresponding extension steps were not observed in the control construct where the G4-forming sequence was disrupted (Supplementary Fig. 12). We consequently defined the lower and higher extension plateaus from force-jump measurements as the folded and unfolded states of G4, respectively (Fig. 5b). We next asked how Mgs1 alters G4 behavior by adding Mgs1 to the previous experimental setup. To assess the effect of Mgs1 on the G4 folding state, we classified the quality-control-passed traces into three classes: “folded”, in which the trace remained at the lower plateau throughout the high-force phase; “unfolding”, in which the trace began at the lower plateau and subsequently showed an extension jump to the higher plateau; and “unfolded”, in which the trace remained at the higher plateau throughout the high-force phase (Fig. 5d). As expected from the preliminary characterization of the experimental setup, most free G4 traces underwent unfolding during the high-force phase (Fig. 5e). In contrast, addition of apo Mgs1 increased the fractions classified as “folded” and “unfolded”, accompanied by a corresponding decrease in the fraction of the “unfolding” class (Fig. 5e). The “unfolded” traces indicate that G4 was already unfolded before the start of the high-force observation interval, suggesting that Mgs1 promotes G4 unfolding and/or stabilizes the unfolded state. Meanwhile, the increased “folded” fraction suggests that a subset of Mgs1-DNA complexes may occupy a nonproductive state that does not proceed to G4 unfolding. We next examined whether nucleotide state influences the G4 unfolding activity of Mgs1. We first tested the effect of ATP by comparing conditions measured using the same DNA molecule within an experimental series. In the presence of ATP, Mgs1 induced an “unfolded fraction” comparable to those observed under apo state (Fig. 5e).

**Fig. 5.**
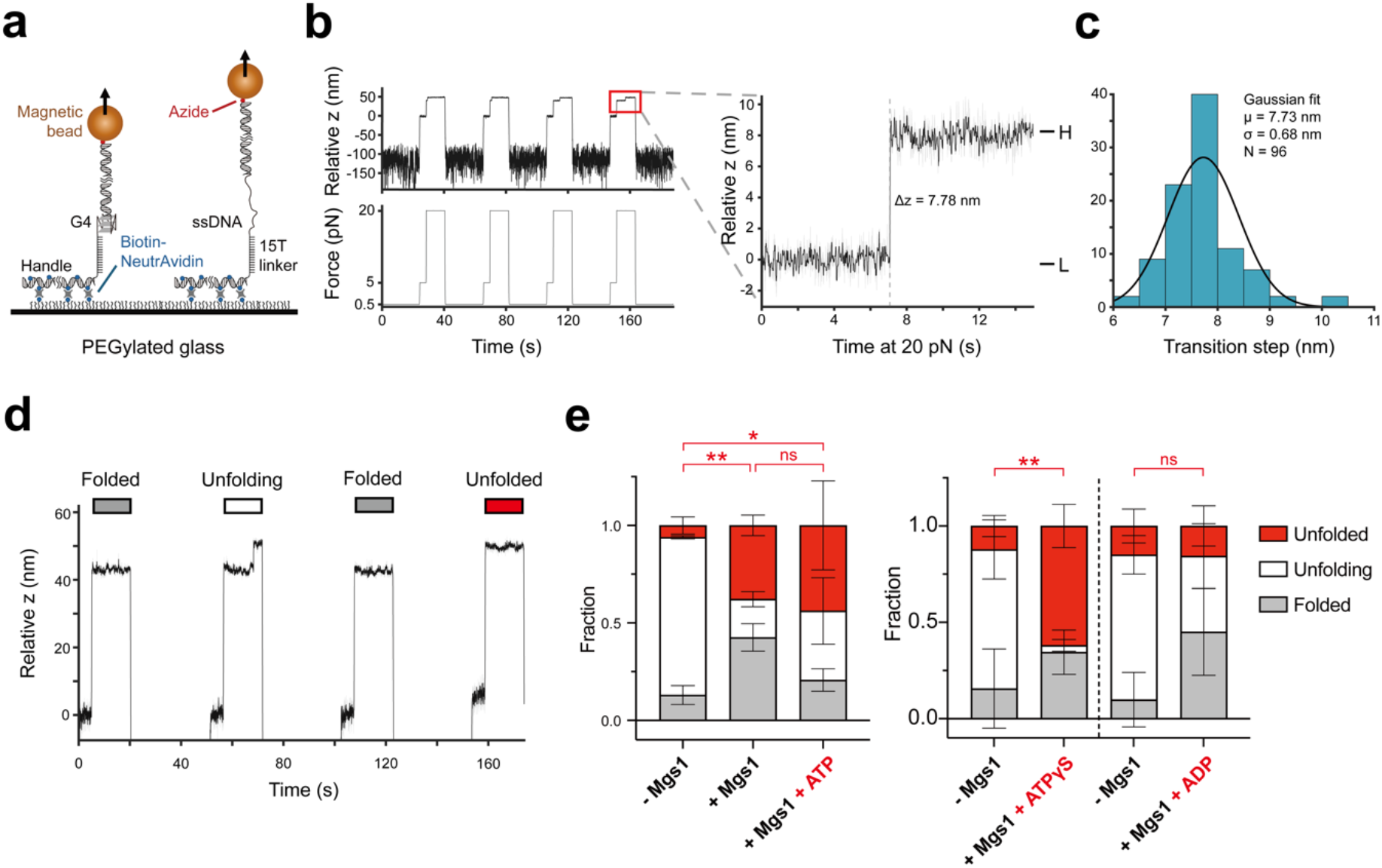
Mgs1 induces G4 unfolding, which is modulated by nucleotide state. **a** Schematic of the magnetic-tweezers construct in the folded (left) and unfolded (right) configurations. The multi-biotin handle was immobilized on a PEGylated glass surface through biotin–NeutrAvidin interactions, whereas the azide-modified handle was coupled to a magnetic bead through DBCO–azide conjugation. The G4-forming sequence and the adjacent T15 linker are positioned in the force-bearing region of the construct. **b** Representative force-jump measurement of a free G4 construct. Each cycle comprised a 30-s incubation at 0.5 pN to ensure G4 refolding, followed by successive 5-s and 15-s observation periods at 5 and 20 pN, respectively, before returning to 0.5 pN. Four consecutive cycles are shown. The lower and upper traces indicate the applied force and relative bead-height, respectively. The boxed region is enlarged at right, showing an unfolding transition during the 20-pN observation period. The lower and higher extension plateaus are labeled “L” and “H”, respectively. Light-gray and black traces represent unfiltered and median-filtered data, respectively. The transition step, determined from the pre- and post-transition plateaus, was 7.78 nm. **c** Distribution of G4 unfolding step sizes measured using the force-jump protocol with a 5-s dwell at 5 pN. The solid line represents a Gaussian fit (mean ± SD = 7.73 ± 0.68 nm; n = 96). **d** Four consecutive force-jump cycles in the presence of Mgs1, classified as “folded” (gray), “unfolding” (white), and “unfolded” (red). Light-gray and black traces show unfiltered and median-filtered data, respectively. **e** Stacked plots for the fractions of force-jump cycles classified as “unfolded”, “unfolding”, or “folded” in the indicated conditions under apo or ATP conditions (left) and ATPγS or ADP conditions (right). For each experimental date, the fractions were calculated as the number of QC-passed cycles classified as each fraction divided by the total number of QC-passed cycles included in the analysis. Bars represent means across independent experimental dates, with SDs indicated by error bars. Red annotations indicate statistical comparisons of the “unfolded” fractions between the indicated conditions (*: *p* < 0.05; **: *p* < 0.01; ns: not significant).

To further dissect the influence of nucleotide state, we measured G4 behavior in the presence of Mgs1 together with ATPγS or ADP, using the corresponding free G4 measurements as controls (Fig. 5e). In the presence of ATPγS, addition of Mgs1 increased the “unfolded” fraction relative to the corresponding free G4 control, whereas in the presence of ADP, Mgs1 did not significantly alter this fraction. Together, these results provide functional evidence for the G4 unfolding activity of Mgs1 and indicate that this activity is affected by nucleotide state.

### Nucleotide state modulates Mgs1-G4 p/T DNA binding and AAA+ layer organization

Since Mgs1-driven G4 unfolding is modulated by nucleotide state as shown by the magnetic tweezer experiments, we next investigated whether nucleotide state governs Mgs1 interaction with G4 p/T DNA. Using fluorescence polarization, we measured the binding affinity of Mgs1 to G4 p/T DNA under four different nucleotide conditions: the apo (nucleotide-free), ATP, ATPγS, or ADP states. Mgs1 exhibited similar binding affinities under the apo and ATP conditions. In contrast, ATPγS increased binding affinity approximately two-fold relative to the apo state, whereas ADP dramatically weakened binding such that the dissociation constant could not be determined within the tested protein concentration range (Fig. 6a). These results indicate that Mgs1-G4 p/T DNA binding can indeed be modulated by nucleotide state.

**Fig. 6.**
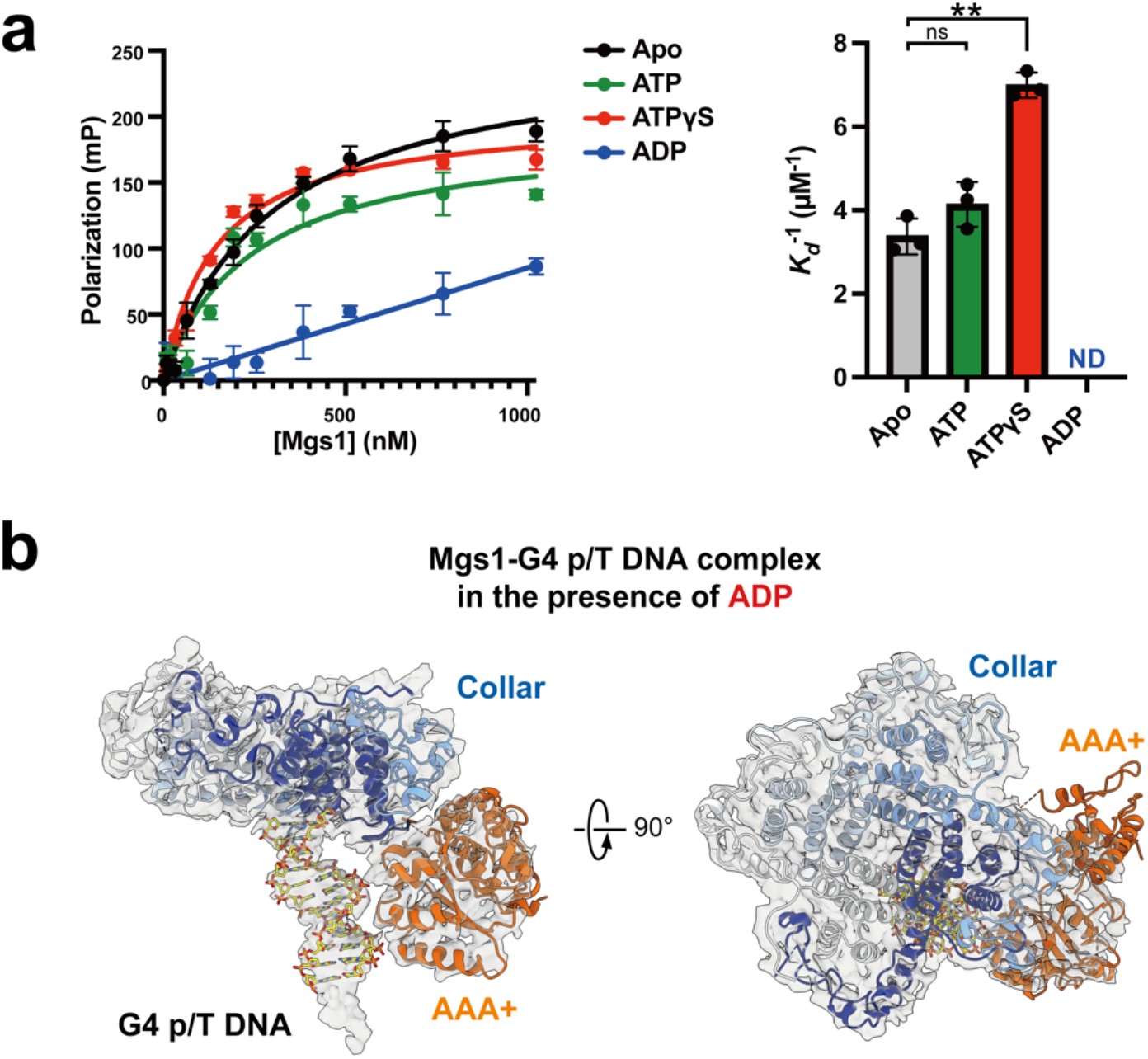
Nucleotide state modulates the binding of Mgs1 to G4 p/T DNA and the organization of the AAA+ layer. **a** Comparison of binding affinities of Mgs1 for G4 p/T DNA in different nucleotide states (apo, ATP, ATPγS, or ADP). Raw binding curves of fluorescence polarization measurements (left) where error bars indicate mean ± s.d (n=3). Binding affinities for the indicated nucleotide states presented as reciprocal dissociation constants (*K_d_*^-1^) (right) where ns: not significant, **: *p* < 0.01 and ND: not determined within the tested protein concentration range due to low affinity. **b** Cryo-EM map and model of the Mgs1-G4 p/T DNA complex in the presence of ADP. The cryo-EM density map is shown as a transparent gray surface. The models of the tetrameric collar and the AAA+ large and small domains were derived from the Mgs1-G4 p/T DNA-ATPγS complex structure and fit as a rigid body using the Fit in map function in ChimeraX. The collar layer is colored in shades of blue (with subunit A in darkest and D in lightest hue), the AAA+ domain in orange, and the G4 p/T DNA in yellow. The combined model comprising the collar domain, a single AAA+ domain, and DNA duplex yielded a local map-model correlation coefficient of 0.53, calculated using Phenix.

To determine whether the weaker binding under the ADP condition was accompanied by structural changes in Mgs1, we performed cryo-EM analysis of the Mgs1-G4 p/T DNA complex in the presence of ADP and compared the resulting reconstruction with the ATPγS-state structure described above. A total of 2,525 micrographs yielded a 3D reconstruction at an overall resolution of 3.69 Å (Supplementary Fig. 13 and Supplementary Table 3). The collar domain and DNA duplex could be fit into the map and the position of the duplex was similar to that in the ATPγS state, located directly beneath the collar cap. However, density in the region corresponding to the 5’-template overhang was not sufficiently resolved, precluding investigation of the configuration of the 5’-template overhang and the interacting surface groove. Additionally, density for the AAA+ half-spiral surrounding the duplex was largely absent, and only a single AAA+ domain could be fit adjacent to the duplex (Fig. 6b). This single AAA+ domain occupied the same position as subunit A in the ATPγS-state structure and maintained a similar orientation relative to the collar domain, suggesting that the missing density corresponded to the AAA+ domains of subunits B-D. This limited AAA+ density may reflect increased flexibility of the AAA+ layer in the ADP state and is consistent with the reduced DNA-binding affinity observed under the same condition. Together, the DNA binding affinity measurements and cryo-EM structures suggest nucleotide-dependent differences in the organization of the Mgs1 AAA+ layer around the DNA duplex.

## DISCUSSION

Mgs1/WRNIP1 contributes to genome stability through its involvement in DNA replication, repair, and related processes, but the structural basis of its activity has remained unknown. Here, our cryo-EM structures of Mgs1 bound to G4-containing primer/template DNA substrates reveal Mgs1 as a tetrameric DNA-binding machine with an unexpected resemblance to RFC-family clamp loaders. The structure explains how Mgs1 recognizes primer/template junctions and reveals a previously unknown mechanism for remodeling G4 DNA. These findings provide a structural framework for how Mgs1/WRNIP1 might act at replication intermediates containing secondary DNA structures that impede replication. Specifically, our structures establish Mgs1 as a tetramer in which the C-terminal collar domains form a stable oligomeric scaffold. Although previous studies suggested Mgs1 forms higher-order assemblies including octamers^21,49^ through the C-terminal domain which was annotated as a leucine zipper^20^, our studies consistently show that Mgs1 is a tetramer whose oligomeric state is maintained independently of DNA and nucleotide. The similarity of the collar organization to that in the crystal structure of bacterial MgsA/RarA^53^ suggests that this tetrameric architecture is a conserved feature of the Mgs1/WRNIP1 family. Notably, however, the AAA+ layer of DNA-bound Mgs1 in the ATPγS state adopts an asymmetric open-ended spiral that differs from the symmetric closed-ring architecture of DNA- and nucleotide-free MgsA/RarA^53,54^, indicating that the assembly of the AAA+ layer is coupled to DNA engagement. The helical arrangement of the AAA+ subunits around the DNA duplex may stabilize intersubunit contacts required for ATP-binding pocket assembly, providing a structural explanation for the stimulation of Mgs1 ATPase activity by DNA.

The overall two-layered collar-AAA+ architecture of Mgs1 resembles the “notched screw cap” architecture of RFC-family clamp loaders that specifically recognize primer/template DNA^51,55,56^. Consistent with this structural similarity, Mgs1 also specifically recognizes the primer/template junction, in agreement with the previously reported primer/template binding preference of WRNIP1^21^. However, Mgs1 differs from RFC in several details of primer/template junction recognition. For example, Mgs1 lacks an equivalent of the RFC separation pin that melts the primer 3’ end^50,56^, but instead has a double arginine (R435 and R436) motif that promotes greater flexibility and bending at the junction. Due to this bend, the 5’-template overhang is redirected out toward the cavity entrance, whereas in RFC, the 5’-overhang exits sideways through a gap between the collar and AAA+ domains. In the duplex-binding central cavity, Mgs1 contacts both the template and primer strands while RFC primarily contacts the template strand^51,56^, suggesting potential differences in substrate selectivity. Furthermore, tetrameric Mgs1 which has one fewer AAA+ subunit than RFC, leaves a larger portion of the duplex exposed. Thus, although Mgs1 and RFC share a common architectural principle for engaging primer/template DNA, Mgs1 represents a distinct adaptation of the clamp loader fold for DNA recognition.

The RFC-like architecture of Mgs1 also bolsters the idea that Mgs1 may have PCNA clamp-related functions at the replication fork, in agreement with previously reported Mgs1/WRNIP1 interactions with the PCNA clamp^9,12^. This does not necessarily imply that Mgs1 itself is a clamp loader per se, as clamp loader-like proteins vary widely in function, acting as clamp loaders in some cases and clamp unloaders in others^57,58^. Given that Mgs1/WRNIP1 preferentially binds ubiquitylated PCNA at stalled replication forks^9^ and that Mgs1 helps mobilize DNA polymerase δ^9^, we currently favor a model in which Mgs1 might act as a “marker” of sites of replication stress. Whether this is a passive recognition involving simultaneous engagement of primer/template DNA and Ub-PCNA, or a more active process involving the mobilization of Ub-PCNA and/or Pol δ at primer/template sites remains to be established.

Another important finding from our work is that Mgs1 can promote G4-unfolding through local DNA engagement. Irrespective of base identity, Mgs1 captures the first 2 nucleotides beyond the primer/template junction in dedicated base-binding pockets. When a G4 is positioned near this junction, as in our G4 p/T DNA substrate, Mgs1 can disrupt G4 structures. This mechanism differs from the strand translocation mechanisms employed by canonical G4 helicases and suggests that Mgs1 may remodel G4s without processively tracking along DNA. Whether Mgs1-dependent G4 unfolding is sufficient for G4 resolution, or instead facilitates access of downstream G4 helicases such as Pif1 or Sgs1 remains an important question for future studies^10,41^. Our results further suggest that nucleotide state regulates this activity primarily by modulating Mgs1-DNA association rather than directly powering G4 unfolding. Mgs1 promoted G4 unfolding in the absence of ATP or in the presence of a non-hydrolyzable ATP analog, whereas ADP, which weakened DNA binding, did not increase the unfolded fraction. Thus, DNA engagement itself may drive G4 destabilization, while progression through the ATPase cycle might regulate the stability and duration of Mgs1 association with DNA. This model suggests that Mgs1 may function differently from processive AAA+ helicases^52^, acting instead as a non-processive DNA binding factor that marks stalled replication sites and coordinates downstream responses. In this respect, Mgs1 may be mechanistically analogous to molecular switches such as ORC or the RFC clamp loader^47,56^, in which ATP hydrolysis does not directly drive substrate remodeling, but rather promotes transitions from a substrate-engaged to a released state.^55,56^ The relatively slow ATPase rate of Mgs1, together with potential interactions with other replication factors, could prolong its residence at stalled replication sites and provide an opportunity for downstream factor recruitment or exchange. Such a mechanism would be well-suited to a genome maintenance factor whose primary role is to recognize stalled replication intermediates rather than to process DNA over long distances.

This nucleotide-dependent regulation may also help explain the distinct roles of Mgs1/WRNIP1 in the protection and restart of stalled replication forks. Previous studies have shown that WRNIP1 ATPase activity is dispensable for stalled or reversed fork protection^29,30^ but required for efficient fork restart^29^. Our studies suggest that the ATPγS-bound state stabilizes a high-affinity DNA-bound conformation which could favor persistent association with stalled or reversed forks, thus protecting DNA. Subsequent progression to the ADP state may weaken DNA binding and reorganize the AAA+ layer, facilitating Mgs1 release or exchange with factors required for fork restart. This provides a testable model in which stable DNA binding supports fork protection, while nucleotide-dependent conformational cycling promotes transition to fork restart. Although our structures do not directly demonstrate these processes at stalled forks *in vivo*, they raise the possibility that different conformational states might be linked to different Mgs1-dependent processes.

Despite insights into how Mgs1 engages G4 p/T DNA, our structures do not fully explain the previously reported binding preference of Mgs1 for G4-containing DNA^39^. One possibility is that the initial recognition of the G4 structure involves regions of Mgs1 that are unresolved in our cryo-EM structures, potentially the N-terminal domain, which might mediate initial G4 recognition prior to the engagement of DNA by the ordered collar-AAA+ core. Our study also does not explain the broad substrate binding activities of Mgs1/WRNIP1, including single-stranded, forked, and flapped DNA^6,13^, as well as ICLs^26^ and R-loops^31,33^. The substantial flexibility between the collar and AAA+ layers observed in our structures suggests that Mgs1 could accommodate a diverse range of DNA substrates in different configurations. However, whether the reported substrates engage the same DNA-binding surfaces, or are recognized through alternative binding modes remains an open question. Further studies dissecting how Mgs1 engages these varied substrates will be necessary to fully define the role of Mgs1 in DNA replication and repair.

Overall, our findings establish Mgs1 as a tetrameric clamp-loader-like DNA recognition apparatus that specifically recognizes primer/template junctions and undergoes nucleotide-dependent changes coupled to G4 processing, DNA binding, and AAA+ organization. Although Mgs1 has been reported to preferentially bind G4-containing DNA substrates, its ability to bind diverse DNA substrates and the structural plasticity of its collar-AAA+ architecture suggest that its function is not restricted to G4-containing substrates. Instead, Mgs1 may act as an adaptable replication-stress factor that engages replication-associated DNA intermediates including G4s, R-loops, or ICLs and uses its ATPase cycle to regulate its association with the DNA substrates, thereby contributing to stalled fork protection and restart. Our work therefore provides a structural and mechanistic framework for understanding how Mgs1/WRNIP1 may protect and remodel stalled replication forks, particularly those challenged by physical barriers during DNA replication.

## METHODS

### Protein purification

Full-length wild-type Mgs1 (1-587 a.a.) was codon-optimized (GenScript) for expression in *Spodoptera frugiperda* 9 (Sf9) insect cells and cloned into a modified pFastBac1 vector that contains a 3x FLAG tag and a TEV protease cleavage site at the N-terminus. Mutations in Mgs1 were introduced using inverse PCR by the KOD plus mutagenesis kit (Toyobo). The cloned plasmids were transformed into DH10Bac competent cells to generate bacmid DNA. Bacmid DNA was transfected into Sf9 cells to produce baculovirus, which was amplified to passage 3 following the guidance of the Bac-to-Bac Baculovirus Expression Kit (Thermo Fisher Scientific). 50 mL of P3 baculovirus was used to infect 1 liter of Sf9 cells at a density of 2.0-3.0 x 10^6^ cells/mL, which were cultured for 48 hours before harvesting by centrifugation at 2,500 xg. Harvested cells were resuspended in lysis buffer (50 mM Tris-HCl (pH 8.0), 100 mM NaCl, 5% [v/v] glycerol) supplemented with cOmplete ULTRA tablets (Roche). The cells were lysed by four freeze-thaw cycles and the cell lysate was centrifuged at 27,216 x *g* for 1 hr 30 min at 4°C. The supernatant after centrifugation was mixed with Anti-DYKDDDDK G1 Affinity Resin (GenScript) which was equilibrated in lysis buffer before use. The mixture of the supernatant and the resin was incubated with tumbling for 1 hr 30 min at 4°C. After incubation, the mixture was loaded onto a gravity column and the protein-bound resin was washed sequentially with 5 column volumes (CVs) each of lysis buffer, wash buffer (50 mM Tris-HCl, pH 8.0, 500 mM NaCl, 5% [v/v] glycerol), and lysis buffer again. Protein was eluted with 5 CV of lysis buffer supplemented with 1.0 mg/mL of FLAG peptide (Apeptide). The sample was diluted to 50 mM NaCl with an equivalent volume of 50 mM Tris-HCl (pH 8.0) buffer and applied to a HiTrap Q HP anion exchange chromatography column (5 mL, Cytiva). The applied protein was eluted with a salt gradient from 50 mM to 1 M NaCl over 20 CV. Peak fractions were pooled and further purified on a Superdex 200 Increase 10/300 GL column equilibrated with the final buffer (25 mM HEPES (pH 7.5) and 100 mM NaCl). The final protein samples were concentrated with an Amicon Ultra 100 kDa MWCO Centrifugal filter (Merck), flash frozen, and stored at −80°C until use.

### DNA substrate preparation

DNA oligonucleotides for G4 p/T DNA, junction-shifted DNA or control p/T DNA, and dsDNA substrates were synthesized by Bionics (South Korea). For fluorescence polarization assays, DNA oligonucleotides were labeled with 6-FAM at the 5’ end. Lyophilized DNA oligonucleotides were dissolved in annealing buffer (10 mM Tris-HCl (pH 8.0) and 50 mM NaCl) to a concentration of 100 µM. To prepare DNA substrates, complementary DNA oligonucleotides were mixed at a 1:1 molar ratio, heated at 95°C for 5 min, and cooled overnight at room temperature.

### Circular dichroism

CD spectra were recorded on a J-1700 Circular Dichroism Spectrophotometer (Jasco). DNA substrates were prepared at a concentration of 15 µM and loaded into a demountable cuvette with a path length of 0.1 or 0.5 mm. CD spectra were collected at room temperature (20.5 ± 1°C) over a wavelength range of 210-320 nm with a data interval of 1 nm. To obtain the CD spectra of DNA substrates, for all measurements, a baseline spectrum recorded in a corresponding buffer (10 mM Tris-HCl, pH 8.0, 50 mM NaCl) without DNA was subtracted from the DNA substrate spectrum. To obtain the CD spectrum derived from the G4, the CD spectrum of control p/T DNA was subtracted from that of G4 p/T DNA.

### Cryo-EM grid preparation and data collection

Mgs1 in complex with G4 p/T DNA or junction-shifted DNA substrates were prepared by mixing Mgs1 tetramer and DNA at a 1.5:1 molar ratio, with a final Mgs1 concentration of 0.9 mg/mL. The samples were supplemented with 1 mM dithiothreitol (DTT), 3 mM MgCl_2_, and 3 mM ATPγS, and incubated for 15 min at room temperature. The sample for Mgs1-G4 p/T DNA in the presence of ADP was prepared in an identical process to that of the Mgs1-G4 p/T DNA in the presence of ATPγS, with the exception that ATPγS was replaced with an equivalent concentration of ADP. The cryo-EM sample for DNA-free Mgs1 was prepared using the same procedure as described for the Mgs1-DNA complexes in the presence of ATPγS, except that no DNA substrates were added to the sample. Before vitrification, octyl β-D-glucopyranoside was added to a final concentration of 0.025% [w/v] to resolve particle orientation bias and improve overall ice quality. Quantifoil R 1.2/1.3 Cu 300 cryo-EM grids were glow-discharged at 15 mA for 60 s using a PELCO easiGlow Glow discharge cleaning system (TED PELLA Inc.) before sample loading. 3 µL of sample was loaded onto the grid and plunge-frozen by a Vitrobot Mark IV (Thermo Fisher Scientific) operated at 15°C and 100% humidity, with a blot force ranging from −2 to 0, and a blot time of 3 s. Cryo-EM micrographs were collected using a 300 kV Titan Krios G4 transmission electron microscope (Thermo Fisher Scientific) equipped with a Falcon 4i camera (Thermo Fisher Scientific). Data were acquired at a pixel size of 1.228 Å, a total electron dose of 60 e^-^/Å^2^ over 60 frames, an energy filter slit width of 10 eV, and a defocus range of −0.8 to −2.4 µm in 0.2-µm steps. For Mgs1 in complex with G4 p/T DNA, G4 1-nt DNA, and G4 4-nt DNA in the presence of ATPγS, Mgs1-G4 p/T DNA complex in the presence of ADP, and DNA-free Mgs1, 5,214, 3,010, 8,293, 2,525, and 5,535 micrographs were collected, respectively.

### Cryo-EM data processing

Cryo-EM data processing was performed using CryoSPARC v4.5.3 for all datasets. For Mgs1 in complex with G4 p/T DNA, a total of 5,214 raw micrographs were preprocessed by Patch Motion Correction and Patch CTF Estimation, followed by manual curation to remove poor exposures. Initial particle picking was performed with Blob Picker, and the particles were extracted with 4x binning, resulting in an initial dataset of 4,282,482 particles. To eliminate junk particles, the particle set was subjected to three rounds of 2D classification, which filtered the dataset to 1,550,181 particles. These particles were then utilized as templates for Template Picker, resulting in a total of 8,448,002 newly selected particles. This particle set was cleaned over four iterative rounds of 2D classification, resulting in 1,627,070 particles. These particles were subjected to Ab-initio Reconstruction followed by Heterogeneous Refinement. A total of 1,410,902 particles yielding a 3D reconstruction with distinct features were subsequently re-extracted without binning. The re-extracted particles underwent a single round of 2D classification, retaining 1,313,342 particles for the final 3D reconstruction. An Ab-initio Reconstruction and subsequent Non-uniform Refinement generated a 3D reconstruction at 3.16 Å resolution. To improve the map quality, Local Motion Correction, Local CTF Refinement, and Global CTF Refinement were performed. The final Non-uniform Refinement resulted in a final 3D map of Mgs1 in complex with G4 p/T DNA at a resolution of 2.77 Å, calculated by the gold-standard Fourier shell correlation (FSC) cut-off criterion of 0.143. Map sharpening was automatically performed during 3D refinement in CryoSPARC utilizing the calculated B-factor, and the local resolution distribution was evaluated using CryoSPARC Local Resolution Estimation. The atomic model of the Mgs1-G4 p/T DNA complex was built based on the final 3D map. The AlphaFold3 prediction models of the Mgs1 AAA+ large domain, small domain and collar domain, and the duplex DNA structure were used as initial models. These models were manually fitted into the density map using ChimeraX. Subsequently, manual model building including Cα tracing and side-chain fitting was performed in Coot with adding DNA bases into the 5’ overhang of the template strand, ATPγS, ADP, and Mg ion models. The model built in Coot was further refined in Phenix using real-space refinement with the refinement setups including global minimization, local grid search, atomic displacement parameter, and occupancy refinement with secondary structure and Ramachandran restraints. Manual adjustments were iteratively performed using Coot to eliminate or reduce Ramachandran, rotamer, and Cβ outliers and improve overall model quality. The final validation statistics were calculated by comprehensive validation in Phenix.

The other cryo-EM datasets were processed using similar workflows, as detailed in the Supplementary Methods.

### Fluorescence polarization

Wild-type or mutant Mgs1 proteins were diluted in assay buffer (25 mM HEPES (pH 7.5) and 100 mM NaCl) to concentrations of 2,048, 1,536, 1,024, 768, 512, 384, 256, 128, 64, 32, and 16 nM. Each protein dilution was dispensed into a 384-well low-volume black flat-bottom microplate (Corning) at 15 µL per well. A protein-free assay buffer was prepared by adding 15 µL for DNA control without protein. DNA substrates labeled with 6-FAM at the 5’ end of the template strand were diluted to 100 nM in assay buffer. Then, 15 µL of the labeled DNA samples were added to each prepared well, resulting in final protein concentrations of 1,024 to 8 nM and a final DNA concentration of 50 nM. For experiments containing nucleotides (ATP, ADP, ATPγS), assay buffer supplemented with 1 mM MgCl_2_ and 1 mM nucleotide was used. After mixing, the plate was incubated for 10 min at 30°C inside a SpectraMax iD5 Multi-Mode Microplate Reader (Molecular Devices). Fluorescence polarization was measured at 30°C with excitation at 485 nm and emission at 535 nm. The fluorescence polarization value of the protein-free DNA control was subtracted from each measurement, and the resulting ΔFP values were used for curve fitting. K_d_ values were determined using the One site – Specific Binding Model in the nonlinear regression module of Prism 10 (GraphPad). All measurements were performed in triplicate.

### ATPase assay

ATPase rates of Mgs1 in the absence or presence of DNA were measured using the EnzChek Phosphate Assay Kit (Thermo Fisher Scientific). Wild-type or mutant Mgs1 proteins were prepared at 200 nM in assay buffer (25 mM HEPES (pH 7.5) and 100 mM NaCl). For measurements in the presence of DNA, Mgs1 was mixed with DNA substrates at final concentrations of 200 nM and 400 nM, respectively, and incubated for 15 min at room temperature before measurement. After incubation, MgCl_2_ and ATP were added to final concentrations of 1 mM to initiate the reaction. Reactions were mixed in a 96-well clear bottom plate (SPL), and absorbance at 360 nm was recorded for 30 min at 30°C at 10 s intervals on a Spark multimode microplate reader (Tecan). Background absorbance from assay buffer alone was subtracted from each measurement. ATPase rates were calculated from a linear range between 100 and 400 s using a phosphate standard curve generated under the same buffer conditions. All measurements were performed in triplicate.

### Magnetic tweezers

#### Sample preparation

DNA tethers comprised a 510-bp double-stranded handle containing multiple biotins, an oligonucleotide cassette containing an adjacent poly(dT)15 linker and either a c-MYC G4-forming sequence (5’-TGAGGGTGGGTAGGGTGGG-3’) or a non-G4 control sequence, and a 1,417-bp double-stranded handle bearing a terminal azide. Both handles were amplified from λ DNA; primers for the azide handle were adapted from You et al. (2014)^59^. The G4 and control cassettes were prepared identically except for their top-strand sequences. After restriction digestion, the azide-handle fragments were re-ligated and joined to the cassette and biotin-labeled handle. Constructs were immobilized on NeutrAvidin-coated PEGylated glass through the biotins and coupled to DBCO-functionalized magnetic beads through the terminal azide. Measurements were performed in 25 mM HEPES (pH 7.5), 100 mM NaCl, 2 mM MgCl_2_, 59.5 nM protocatechuate 3,4-dioxygenase and 2.5 mM protocatechuic acid. Oligonucleotide sequences and procedures for PCR, annealing, digestion, ligation, bead functionalization and flow-cell assembly are described in Supplementary Methods.

#### Magnetic-tweezers measurements and analysis

Measurements were acquired at 100 Hz using the setup described by Park et al. (2026)^60^. Single tethers were selected by magnet rotation and DNA-like force-extension behavior. Each experimental series sequentially measured free G4, wild-type Mgs1 alone (1 µM), and Mgs1 with 2 mM ATP, ATPγS or ADP in the same flow cell. Approximately three force ramps followed each injection before force-jump acquisition; no fixed post-injection incubation was imposed. Force ramps increased from approximately 0.5 to 30 pN at 1 pN/s and returned at the same rate, followed by 30 s at 0.5 pN for G4 refolding. Force-jump cycles comprised 30 s at 0.5 pN, a 5-pN reference dwell, and 15 s at 20 pN. The 5-pN dwell was 2 s for ATP experiments and 5 s for ATPγS and ADP experiments. Valid force-jump cycles were classified as “folded”, “unfolding”, or “unfolded”. Only dates with classification coverage greater than 60% were included. Each nucleotide cohort comprised three independent experimental dates; cycles collected within a date were treated as repeated technical observations. Date-level values were summarized as mean ± SD, and conditions measured within the same series were treated as matched observations. Preprocessing, quality-control thresholds, state-classification criteria and statistical procedures are described in Supplementary Methods.

## DATA AVAILABILITY

The cryo-EM maps and structural coordinates presented in this study have been deposited in the EMDB and PDB databases with the following accession codes: Mgs1-G4 p/T DNA-ATPγS (EMD-83355; PDB 45LR); Mgs1-G4 p/T 1nt DNA-ATPγS (EMD-83357; PDB 45LT); Mgs1-G4 p/T 4nt DNA-ATPγS (EMD-83360; PDB 45LN); Mgs1-ATPγS (EMD-83362); and Mgs1-G4 p/T DNA-ADP (EMD-83363).

## ACKNOWLEDGEMENTS

We thank the members of the Song lab and Dr. Jung-Shin Lee (Kangwon National University) for helpful discussions. We thank KAIST Analysis Center for Research Advancement (KARA) for supporting cryo-EM data collection and Global Science Data Center (GSDC) and KREONET at Korea Institute of Science and Technology Information (KISTI) for providing computing resources for data processing. We thank Dr. Hyun Kyu Song (Korea University) and the members of his laboratory for providing access to a microplate reader for fluorescence polarization measurements.

## AUTHOR CONTRIBUTIONS

C.C., J.S., and M.J.S. conceptualized the study and supervised all experiments. S.W., C.C., and G.P. performed experiments and analyzed data. All authors reviewed the data and wrote the paper.

## SUPPLEMENTARY FIGURES

**Supplementary Fig. 1.**
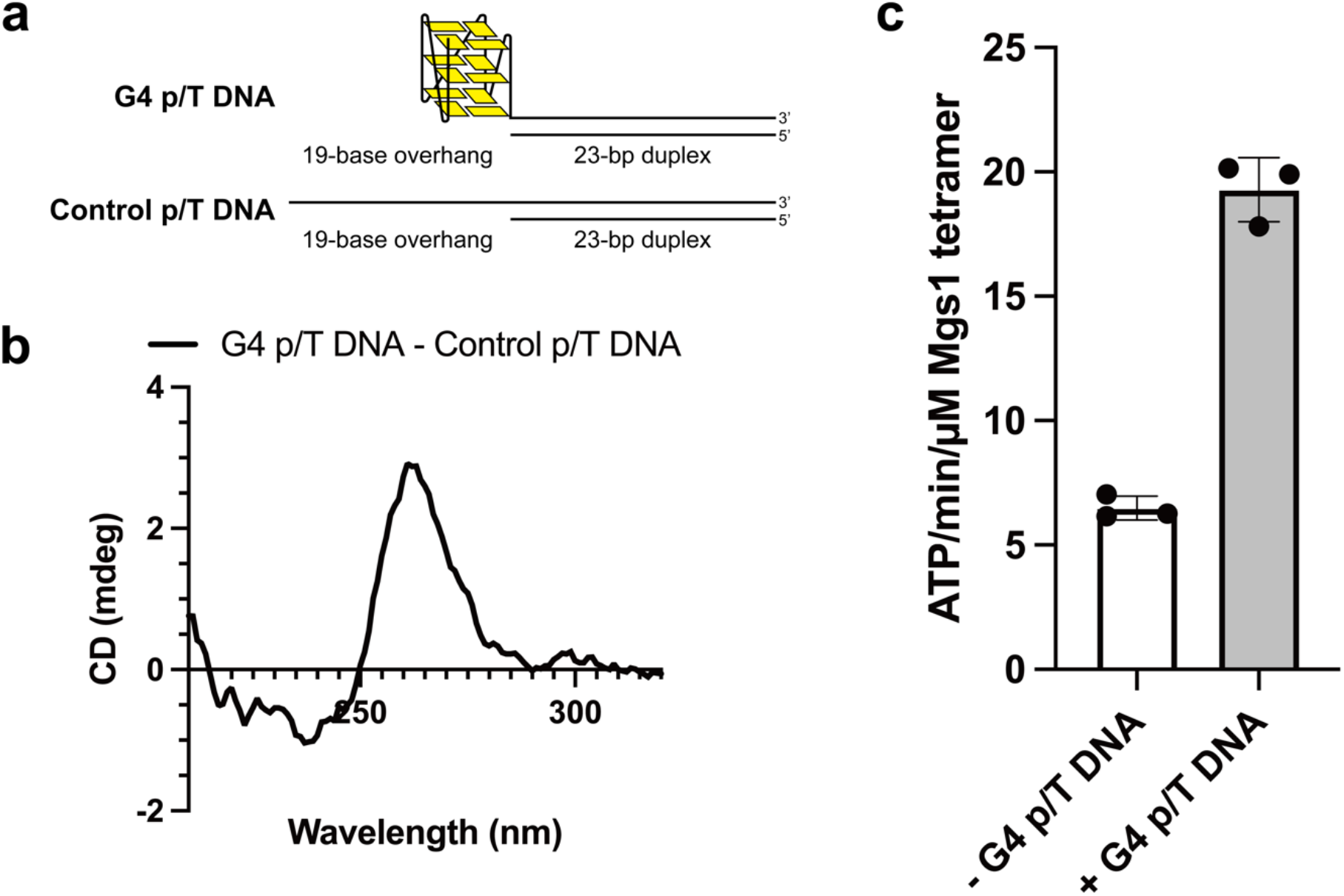
G4 p/T DNA adopts a parallel G4 structure and stimulates the ATPase activity of Mgs1. **a** Schematic diagrams of the G4 p/T DNA and control p/T DNA substrates. **b** Difference circular dichroism (CD) spectrum obtained by subtracting the spectrum of control p/T DNA from that of G4 p/T DNA. **c** ATPase activity of Mgs1 in the absence or presence of G4 p/T DNA, presented as the number of ATP molecules hydrolyzed per minute per Mgs1 tetramer. Error bars indicate mean ± s.d. (*n* = 3).

**Supplementary Fig. 2.**
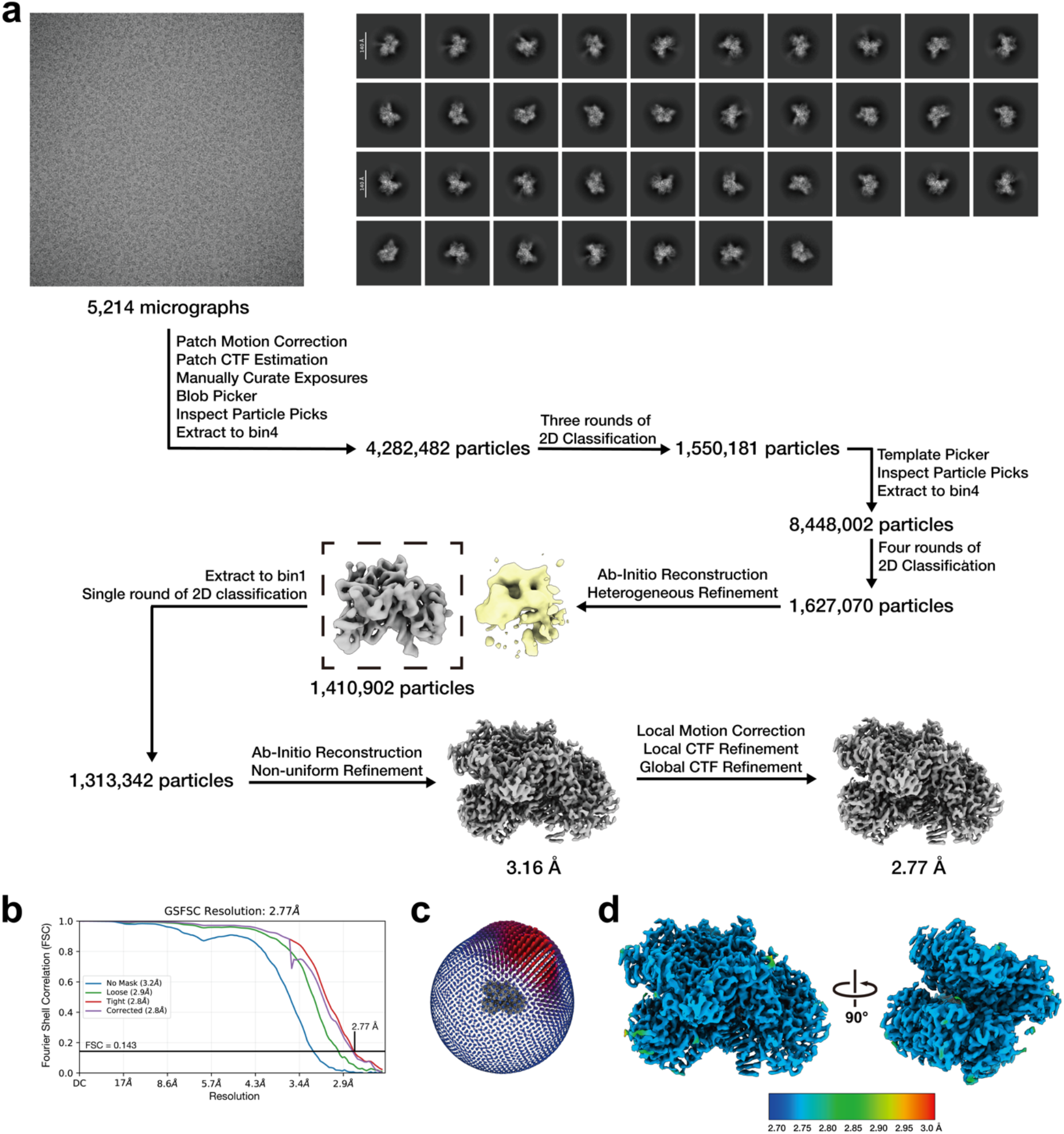
Cryo-EM data processing of the Mgs1-G4 p/T DNA complex in the presence of ATPγS. **a** Representative cryo-EM micrograph, 2D class averages, and data processing workflow using CryoSPARC v4.5.3. **b** Gold-standard Fourier Shell Correlation (FSC) curve for the final reconstruction. The overall resolution was estimated to be 2.77 Å at an FSC threshold of 0.143. **c** Orientation distribution of the particles used for the final reconstruction. **d** Local resolution map of the Mgs1-G4 p/T DNA complex in the presence of ATPγS. Detailed statistics are presented in Supplementary Table 2.

**Supplementary Fig. 3.**
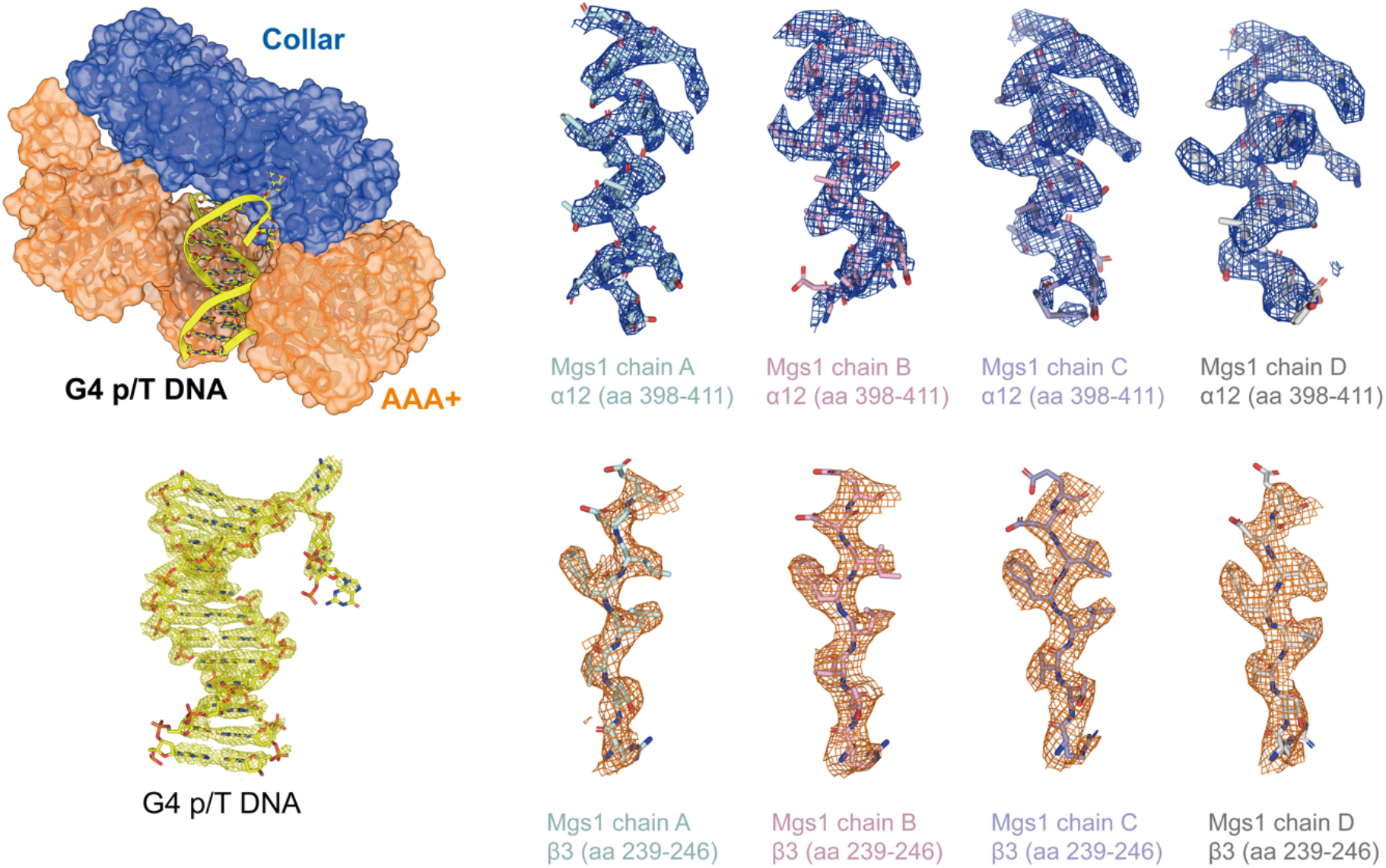
Representative cryo-EM densities of the Mgs1-G4 p/T DNA complex in the presence of ATPγS. Cryo-EM densities and fitted atomic models are shown for α12 (collar domain, aa 398-411) and β3 (AAA+ domain, aa 239-246) of Mgs1 subunits A-D and G4 p/T DNA. Atomic models of Mgs1 subunits A-D are colored cyan, pink, purple, and gray, respectively, and the G4 p/T DNA is colored yellow. Cryo-EM densities for α12, β3, and G4 p/T DNA rendered as meshes and contoured at 15.0 sigma.

**Supplementary Fig. 4.**
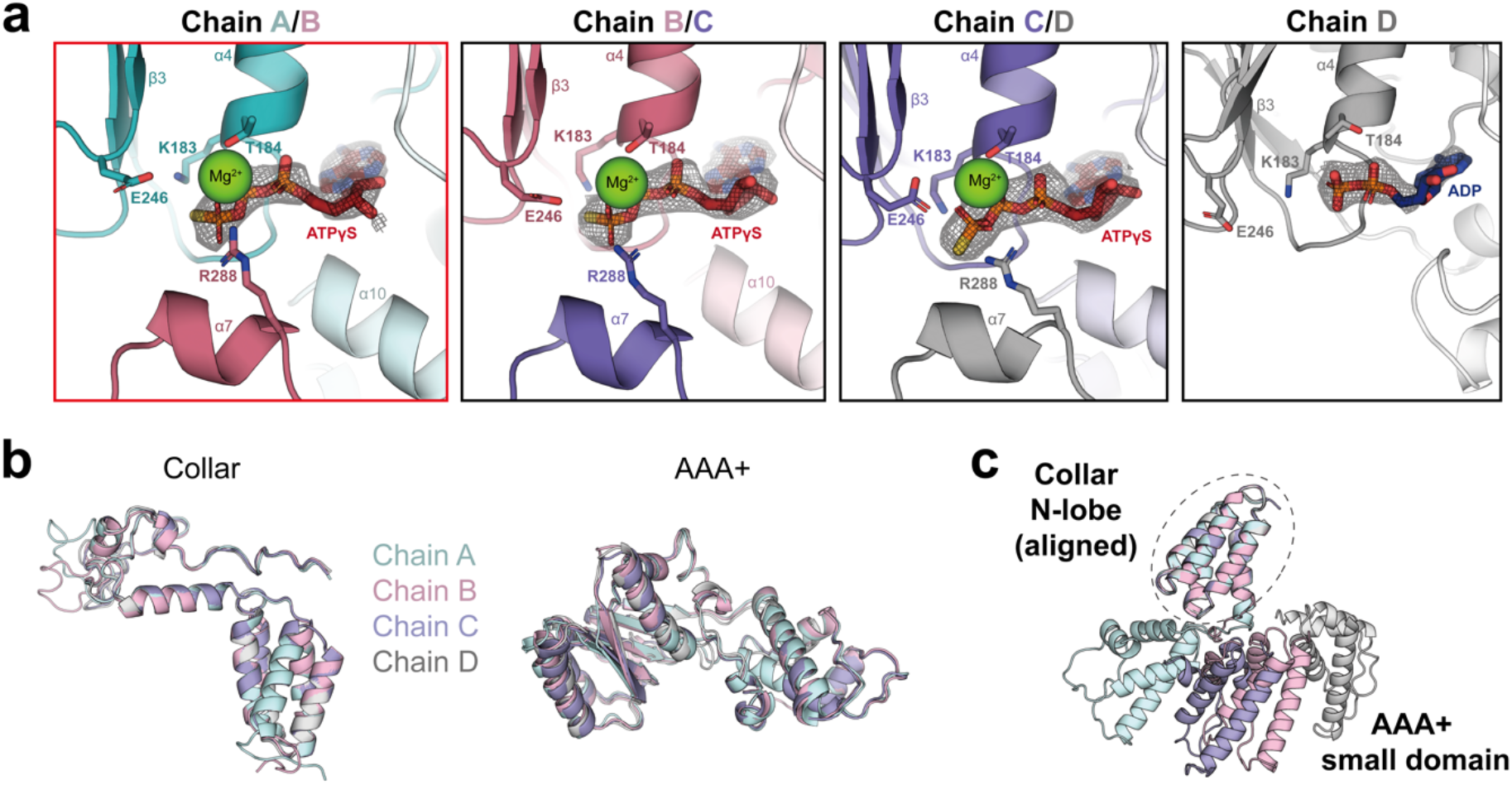
Oligomerization interfaces of the collar and AAA+ layers in the Mgs1 tetramer. **a** Detailed views of the ATP-binding pockets containing ATPγS at the A/B, B/C, and C/D interfaces and ADP in subunit D. Nucleotides are shown together with their corresponding cryo-EM density maps contoured at 15.0 sigma. **b** Structural superimposition of the collar domains (left) and AAA+ domains (right) of subunits A-D. **c** Superimposition of subunits A-D based on alignment of the collar N-lobes, showing the distinct relative positions of the AAA+ small domains. Because the AAA+ small domain of subunit D was only partially resolved, the small domain of subunit A was superimposed onto the resolved region of subunit D to represent the orientation of the complete small domain of subunit D.

**Supplementary Fig. 5.**
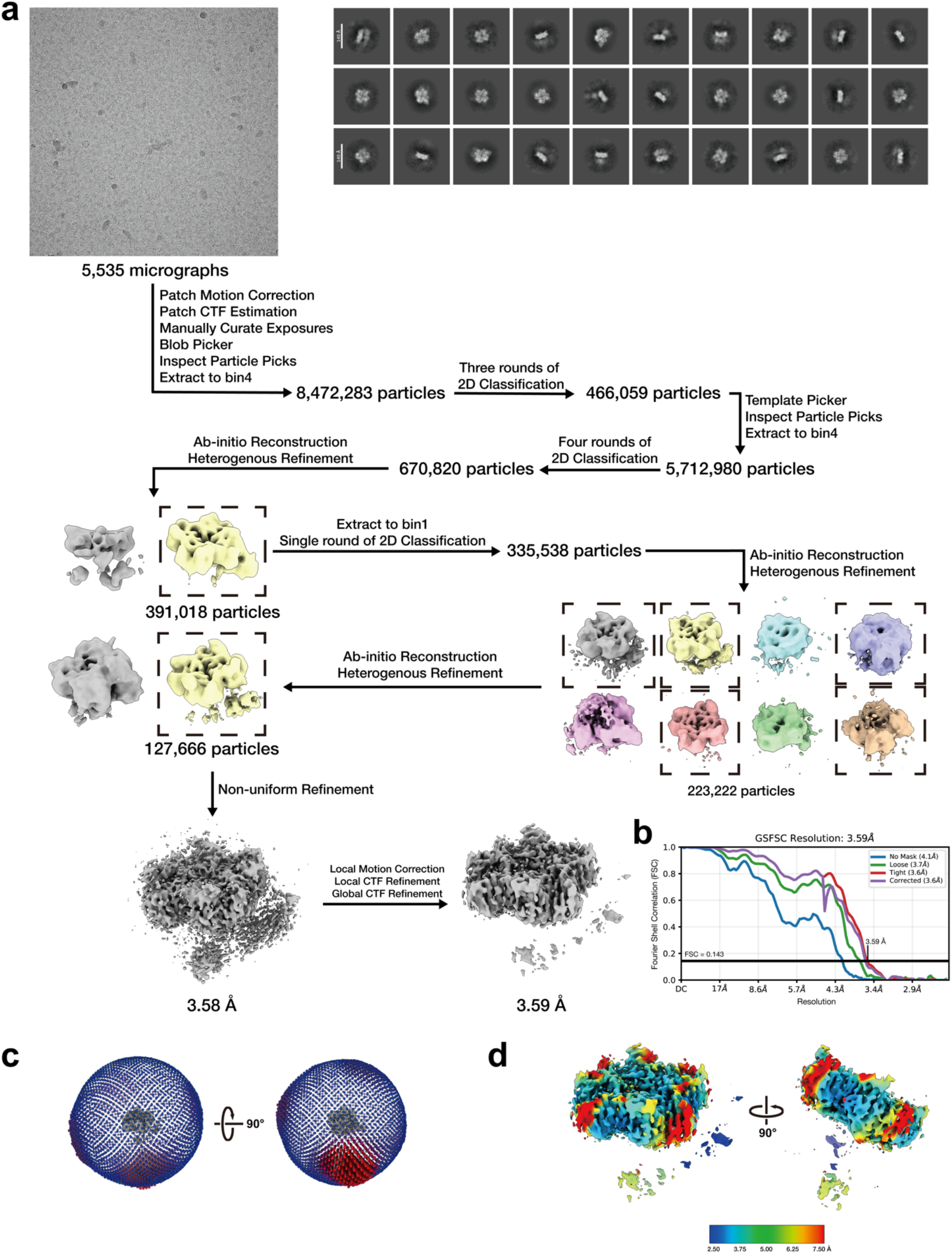
Cryo-EM data processing of DNA-free Mgs1 in the presence of ATPγS. **a** Representative cryo-EM micrograph, 2D class averages, and data processing workflow using CryoSPARC v4.5.3. **b** Gold-standard Fourier Shell Correlation (FSC) curve for the final reconstruction. The overall resolution was estimated to be 3.59 Å at an FSC threshold of 0.143. **c** Orientation distribution of the particles used for the final reconstruction. **d** Local resolution map of the DNA-free Mgs1 in the presence of ATPγS. Detailed statistics are presented in Supplementary Table 3.

**Supplementary Fig. 6.**
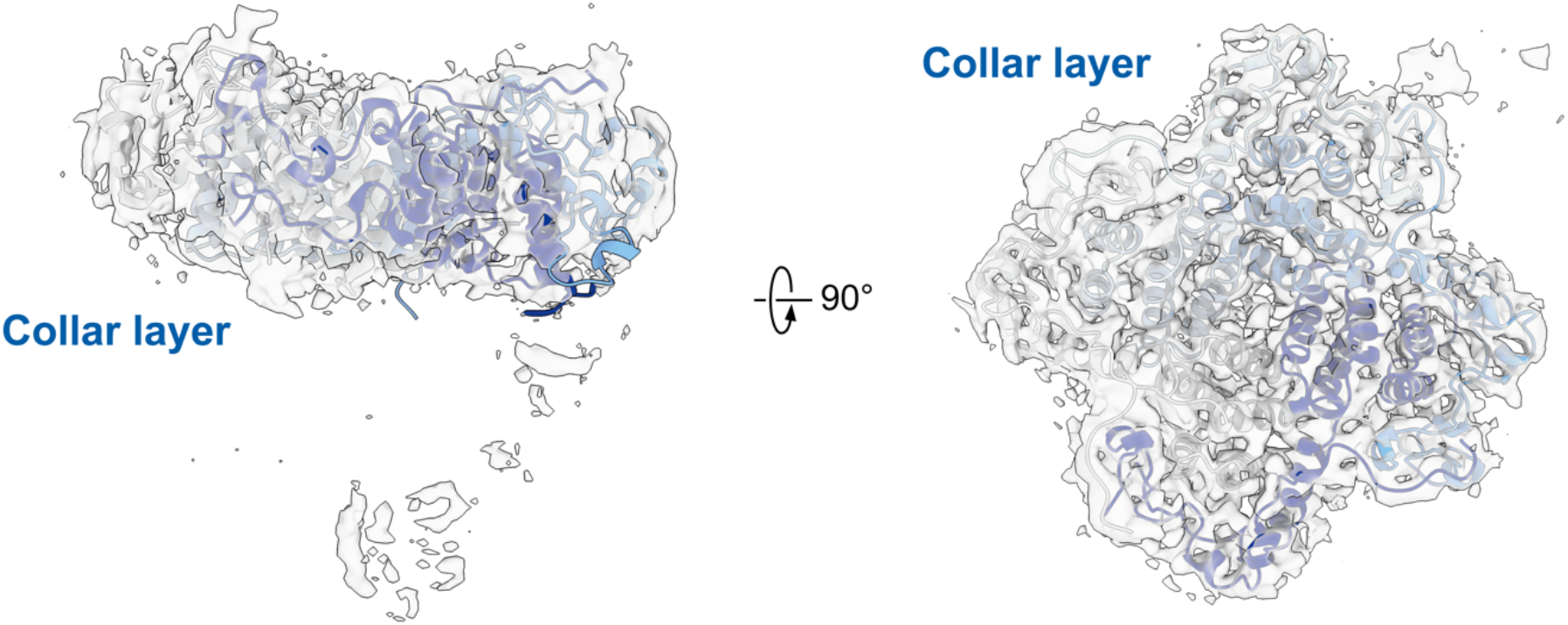
Cryo-EM density of DNA-free Mgs1 in the presence of ATPγS and the fitted atomic model for the collar layer. The cryo-EM density reconstructed as described in Supplementary Fig. 6 is shown with the fitted atomic model of the collar layer derived from the structure of Mgs1-G4 p/T DNA-ATPγS. The four subunits of the collar domain are colored in graded shades of blue, and the cryo-EM density map is shown as a transparent gray surface. The fitted collar domain yielded a local map-model correlation coefficient of 0.62, calculated using Phenix.

**Supplementary Fig. 7.**
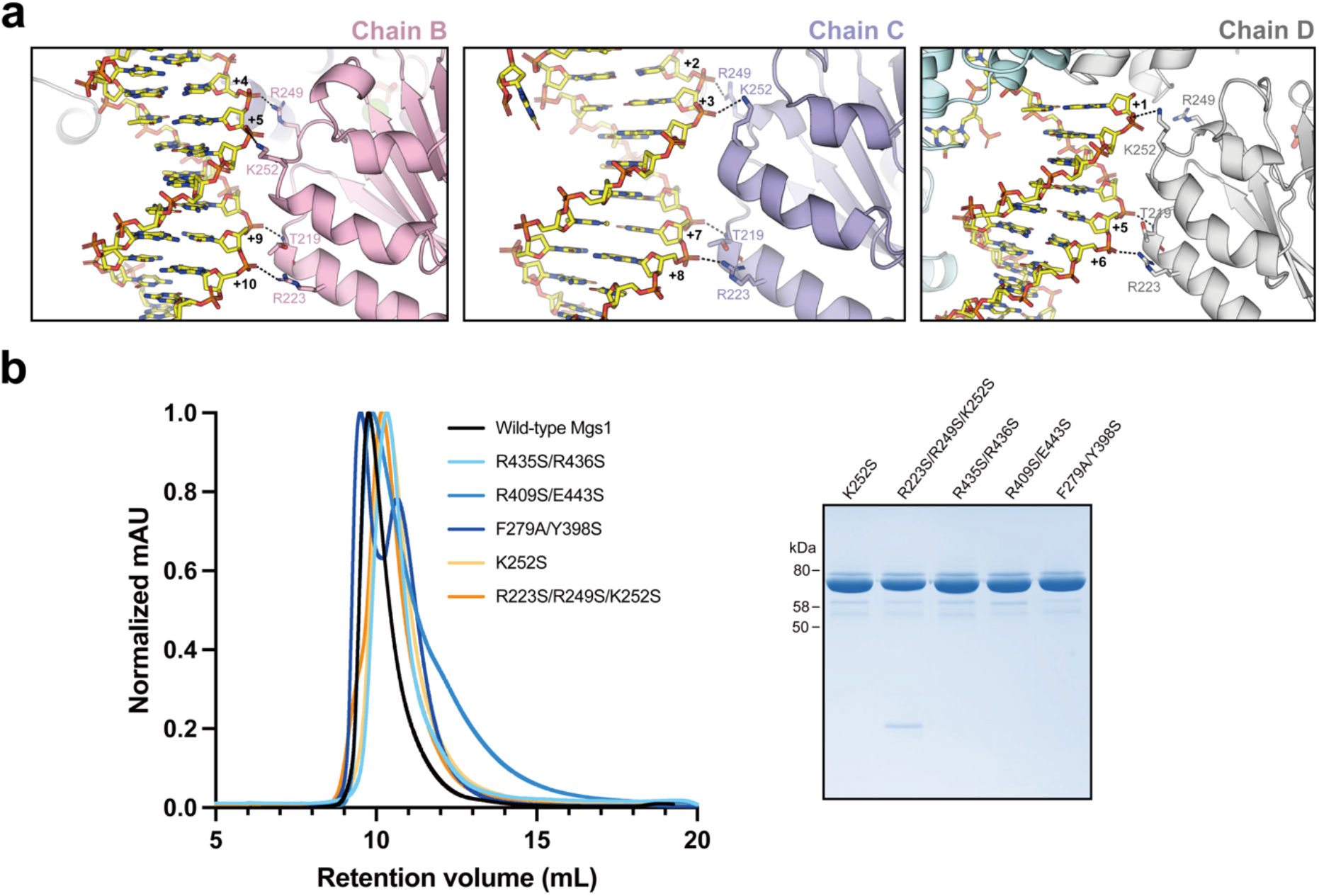
Structural and mutational analyses of the Mgs1-G4 p/T DNA-binding interface. **a** Detailed views of the interactions between Mgs1 subunits B-D and G4 p/T DNA. Subunits B, C, and D are colored pink, purple, and gray, respectively, and the DNA is colored yellow. Residues involved in DNA interactions are shown as sticks. Dashed lines indicate electrostatic interactions. **b** Size-exclusion chromatography profiles of wild-type Mgs1 and Mgs1 mutants (left), and SDS-PAGE analysis of the purified mutant proteins (right). Molecular mass markers are indicated. Mgs1-F279A/Y398S exhibited an additional peak at approximately 11 mL, in addition to the peak at approximately 10 mL observed for wild-type Mgs1 and the other mutants. Only fractions from the peak at approximately 10 mL were pooled and used in subsequent experiments.

**Supplementary Fig. 8.**
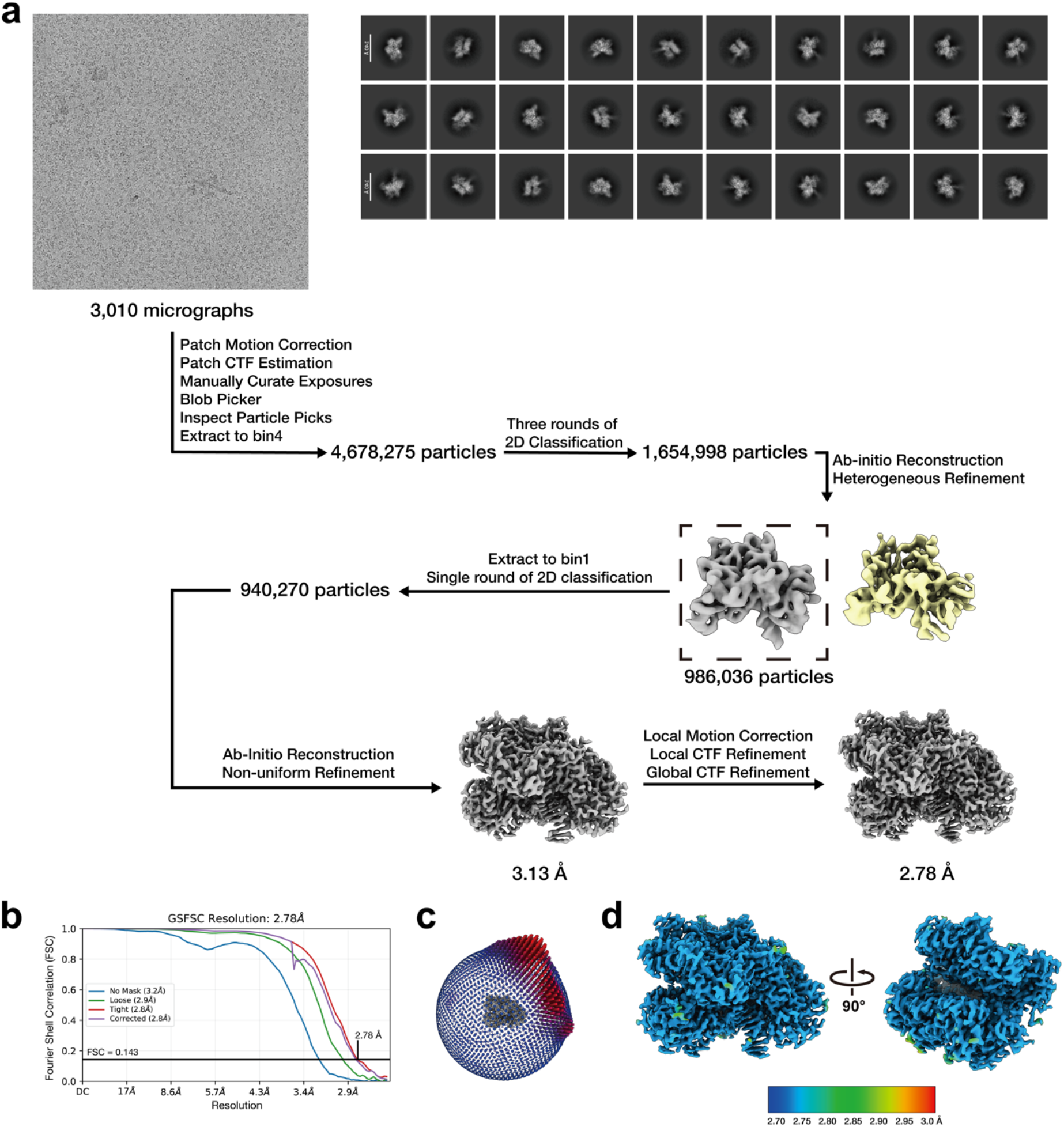
Cryo-EM data processing of the Mgs1-G4 1-nt DNA complex in the presence of ATPγS. **a** Representative cryo-EM micrograph, 2D class averages, and data processing workflow using CryoSPARC v4.5.3. **b** Gold-standard Fourier Shell Correlation (FSC) curve for the final reconstruction. The overall resolution was estimated to be 2.78 Å at an FSC threshold of 0.143. **c** Orientation distribution of the particles used for the final reconstruction. **d** Local resolution map of the Mgs1-1-nt junction-shifted DNA complex in the presence of ATPγS. Detailed statistics are presented in Supplementary Table 2.

**Supplementary Fig. 9.**
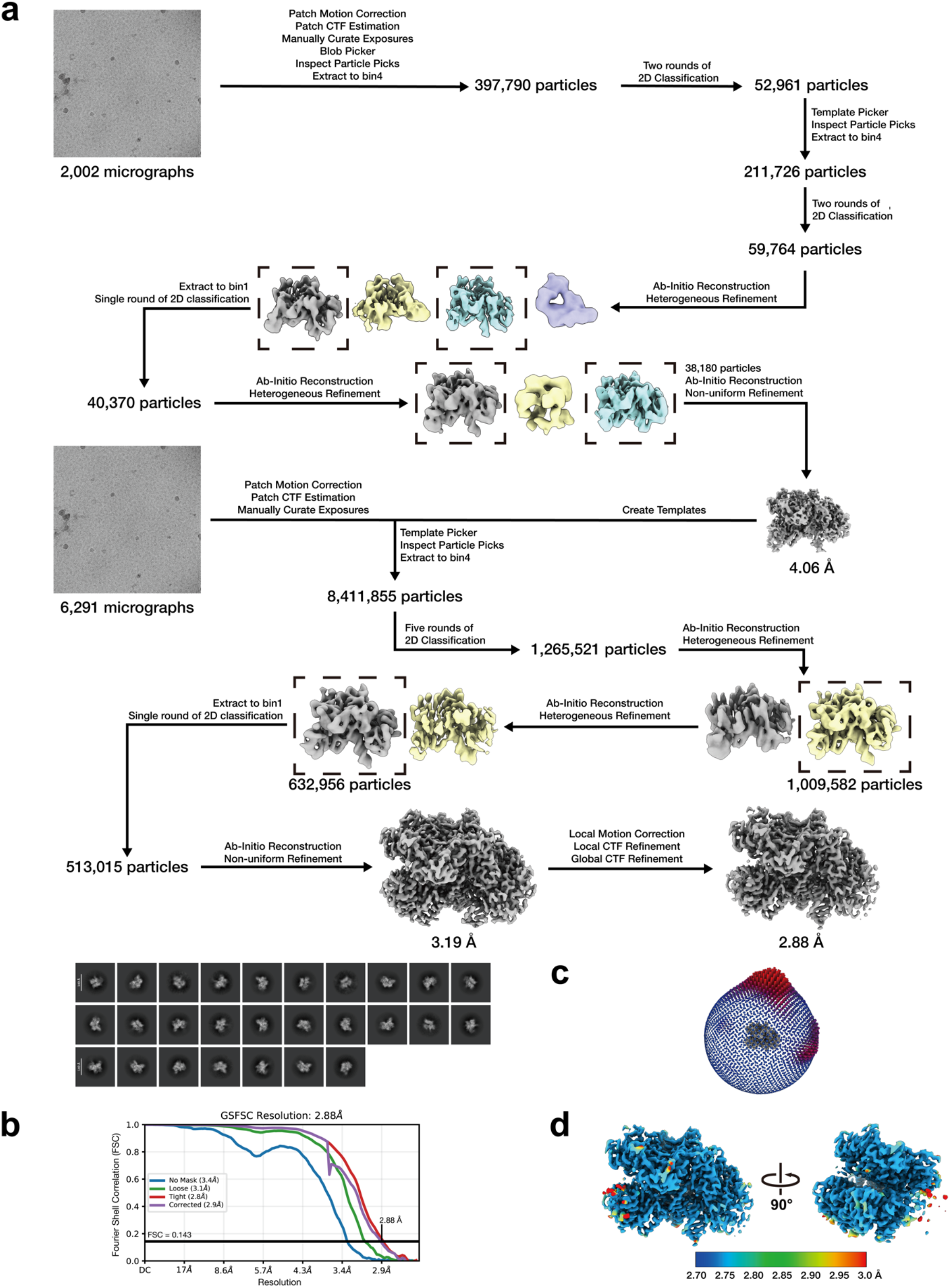
Cryo-EM data processing of the Mgs1-G4 4-nt DNA complex in the presence of ATPγS. **a** Representative cryo-EM micrograph, 2D class averages, and data processing workflow using CryoSPARC v4.5.3. **b** Gold-standard Fourier Shell Correlation (FSC) curve for the final reconstruction. The overall resolution was estimated to be 2.88 Å at an FSC threshold of 0.143. **c** Orientation distribution of the particles used for the final reconstruction. **d** Local resolution map of the Mgs1-4-nt junction-shifted DNA complex in the presence of ATPγS. Detailed statistics are presented in Supplementary Table 2.

**Supplementary Fig. 10.**
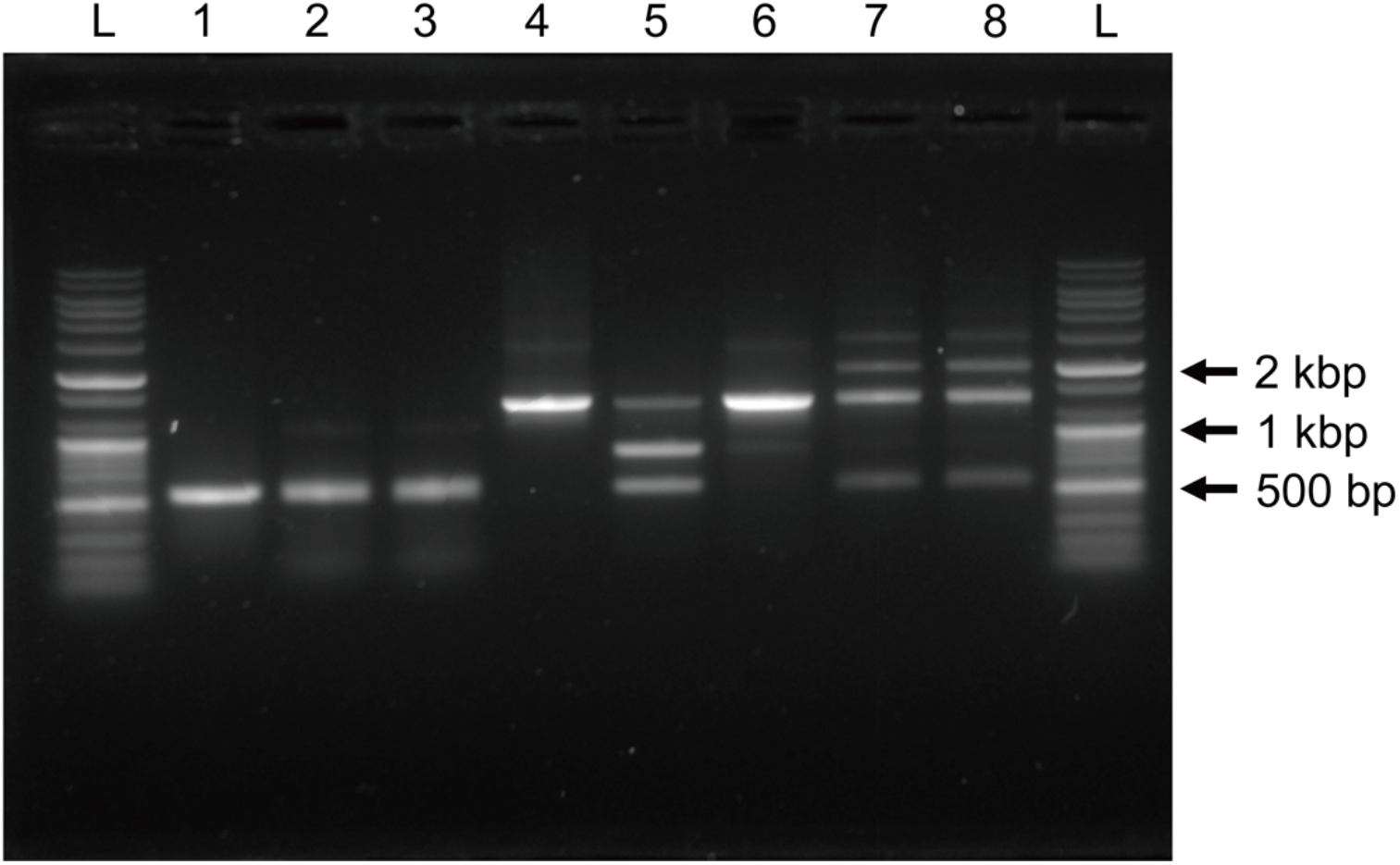
Agarose-gel verification of DNA-handle processing and final construct assembly. DNA samples were resolved on a 1% agarose gel in 1× TAE buffer at 100 V for 30 min. Lanes L, 100 bp Plus DNA Ladder; lane 1, biotin handle treated with XbaI and rSAP (282 ng); lane 2, biotin handle ligated with the G4-containing oligonucleotide construct (290 ng); lane 3, biotin handle ligated with the control oligonucleotide construct (212.5 ng); lane 4, untreated azide handle (308.2 ng); lane 5, Esp3I-digested azide handle (267.8 ng); lane 6, ligated azide-handle product (285.2 ng); lane 7, final G4-containing construct (264 ng); and lane 8, final control construct (233 ng). The final construct lanes contained prominent products migrating near the expected approximately 2-kbp region, together with lower-molecular-weight species that likely represent unligated or incompletely ligated intermediates.

**Supplementary Fig. 11.**
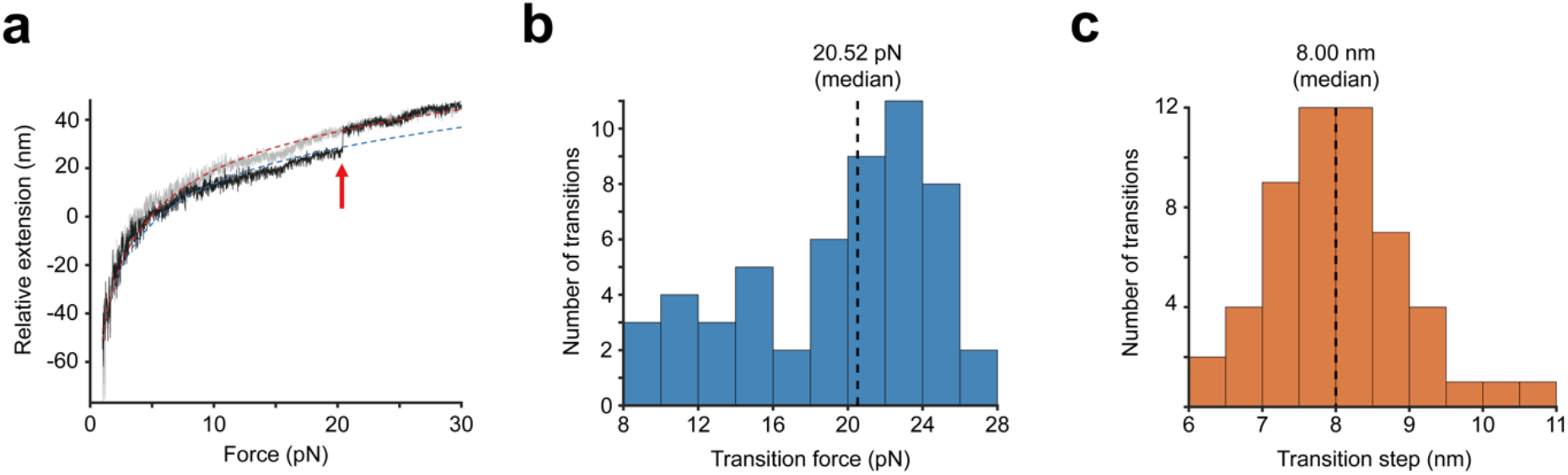
Determination of the force regime for G4 magnetic tweezer experiments by a force-ramp protocol. **a** Representative force–extension curve obtained by increasing the force from approximately 0.5 to 30 pN at 1 pN/s and subsequently decreasing it at the same rate. The dark and light gray traces denote the force-increasing and force-decreasing branches, respectively. The blue and red dashed lines indicate reference WLC curves for the folded and unfolded states, respectively. The arrow marks the detected unfolding transition. The extension was referenced to the value measured near 5 pN and is therefore presented as relative extension. **b** Distribution of the transition forces for QC-accepted unfolding events detected during the force-increasing phase. The dashed line indicates the median transition force of 20.52 pN. **c** Distribution of the corresponding transition-step sizes. The dashed line indicates the median step size of 8.00 nm. A total of 53 transitions from 9 tethers were included in **b** and **c**.

**Supplementary Fig. 12.**
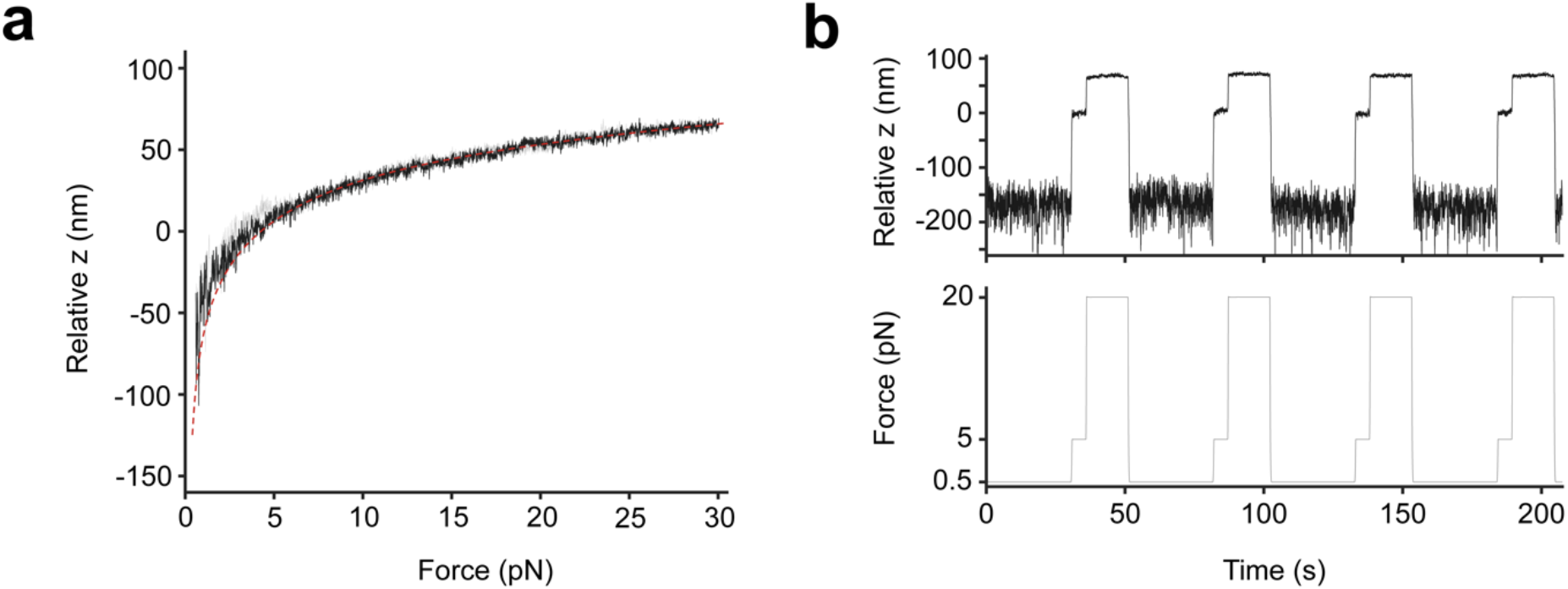
Characterization of control DNA unfolding. **a** Representative force-extension curve of the sequence-matched control construct in which the G4-forming sequence was disrupted. Force was increased from 0.5 to 30 pN and subsequently decreased to 0.5 pN at 1 pN/s. The black and light-gray traces represent the force-increasing and force- decreasing branches, respectively. The red dashed line indicates the predicted force-extension response of the unstructured control construct based on the worm-like chain model. No discrete extension transition was observed during force application. **b** Representative force-jump measurement of the control construct. Force was sequentially changed from 0.5 to 5 and 20 pN and then returned to 0.5 pN. Four consecutive cycles are shown. The upper trace represents the relative bead-height signal, and the lower trace represents the applied force. No discrete step-like transition was observed during the 20-pN observation periods.

**Supplementary Fig. 13.**
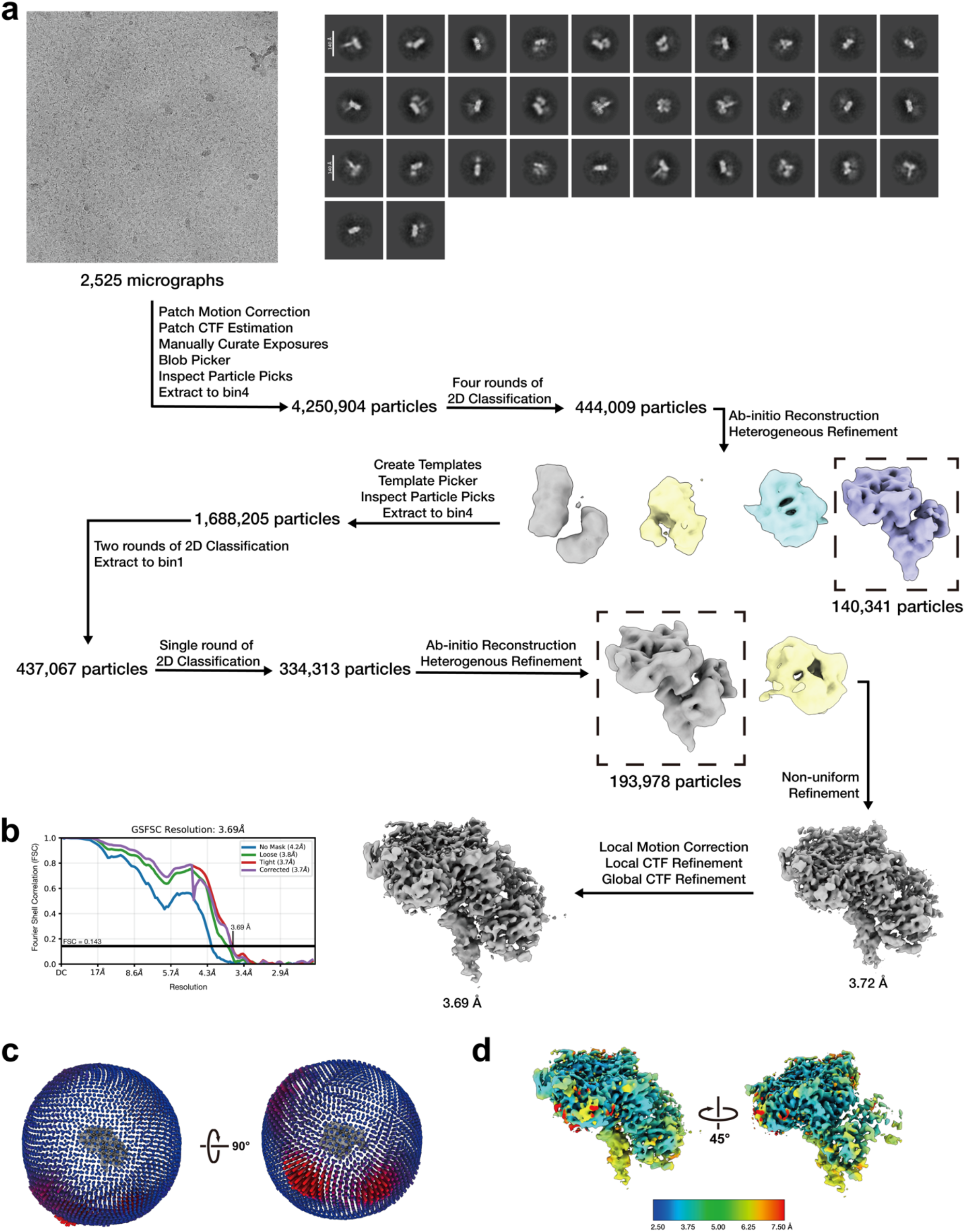
Cryo-EM data processing of the Mgs1-G4 p/T DNA complex in the presence of ADP. **a** Representative cryo-EM micrograph, 2D class averages, and data processing workflow using CryoSPARC v4.5.3. **b** Gold-standard Fourier Shell Correlation (FSC) curve for the final reconstruction. The overall resolution was estimated to be 3.69 Å at an FSC threshold of 0.143. **c** Orientation distribution of the particles used for the final reconstruction. **d** Local resolution map of the Mgs1-G4 p/T DNA complex in the presence of ADP. Detailed statistics are presented in Supplementary Table 3.

## SUPPLEMENTARY TABLES

**Supplementary Table 1.**
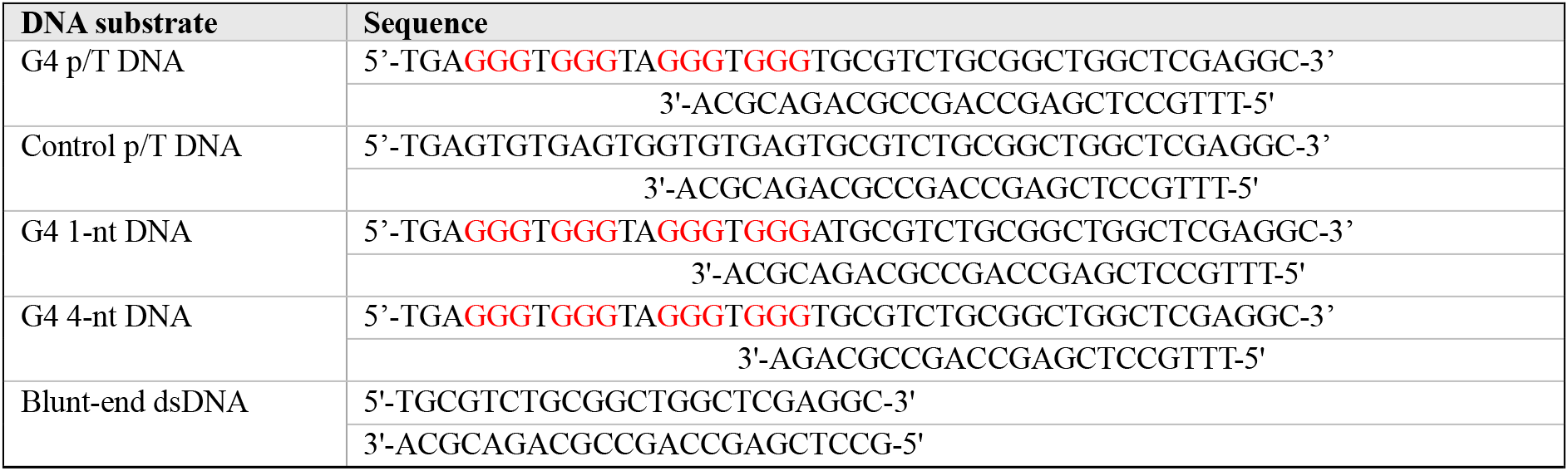
DNA oligonucleotides used in this study.

**Supplementary Table 2.** Cryo-EM data collection and validation statistics.

| **Data collection and processing** |  |  |  |
|  | **Mgs1-G4 p/T DNA-ATPγS<br>(EMD-83355, PDB ID: 45LR)** | **Mgs1-G4 1-nt DNA-ATPγS<br>(EMD-83357, PDB ID: 45LT)** | **Mgs1-G4 4-nt DNA-ATPγS<br>(EMD-83360, PDB ID: 45LW)** |
|---|---|---|---|
| Camera | Falcon 4i | Falcon 4i | Falcon 4i |
| Magnification (nominal) | x105,000 | x105,000 | x105,000 |
| Voltage (kV) | 300 | 300 | 300 |
| Number of micrographs | 5,214 | 3,010 | 8,293 |
| Electron exposure (e-/Å<sup>2</sup>) | 60 | 60 | 60 |
| Number of frames collected | 60 | 60 | 60 |
| Energy filter slit width (eV) | 10 | 10 | 10 |
| Defocus range (µm) | -0.8 to -2.4 | -0.8 to -2.4 | -0.8 to -2.4 |
| Pixel size (Å) | 1.228 | 1.228 | 1.228 |
| Symmetry imposed | C1 | C1 | C1 |
| Initial particle images (no.) | 4,282,482 | 4,678,275 | 8,411,855 |
| Final particle images (no.) | 1,313,342 | 940,270 | 513,015 |
| Map resolution (Å)<br>(masked) | 2.77 | 2.78 | 2.88 |
| FSC threshold | 0.143 | 0.143 | 0.143 |
| Map sharpening B factor (Å<sup>2</sup>) | 108.7 | 106.4 | 101.7 |
| **Refinement** |  |  |  |
| Final EM map | EMD-83355 | EMD-83357 | EMD-83360 |
| Atomic model | PDB ID: 45LR | PDB ID: 45LT | PDB ID: 45LW |
| Initial model used | Alphafold3 prediction model for Mgs1 and DNA duplex | Atomic model of Mgs1-G4 p/T DNA-ATPγS complex | Atomic model of Mgs1-G4 p/T DNA-ATPγS complex |
| Refinement package | Phenix | Phenix | Phenix |
| **Model-map scores** |  |  |  |
| Model-map correlation Coefficients CC (masked) | 0.82 | 0.82 | 0.84 |
| **Model composition** |  |  |  |
| Non-hydrogen atoms | 14,192 | 14,061 | 14,147 |
| Protein residues | 1,692 | 1,677 | 1,687 |
| Nucleotide bases | 27 | 27 | 27 |
| **B factors (Å<sup>2</sup>)** |  |  |  |
| Protein (min / max / mean) | 30.00 / 209.58 / 113.64 | 65.91 / 193.31 / 111.99 | 30.00 / 182.22 / 101.38 |
| Nucleotide (min / max / mean) | 84.20 / 204.57 / 130.31 | 81.16 / 188.19 / 130.36 | 20.00 / 183.19 / 104.03 |
| Ligand (min / max / mean) | 82.51 / 153.60 / 102.44 | 84.02 / 145.66 / 104.57 | 73.67 / 128.64 / 93.62 |
| **R.m.s. deviations** |  |  |  |
| Bond lengths (Å) | 0.003 | 0.002 | 0.004 |
| Bond angles (°) | 0.592 | 0.526 | 0.658 |
| Cβ outliers (%) | 0 | 0 | 0 |
| **Validation** |  |  |  |
| MolProbity score | 1.73 | 1.80 | 1.75 |
| Clash score | 4.38 | 3.78 | 3.83 |
| Poor rotamers (%) | 2.41 | 3.11 | 2.82 |
| **Ramachandran plot** |  |  |  |
| Favored (%) | 96.53 | 96.18 | 96.39 |
| Allowed (%) | 3.47 | 3.82 | 3.61 |
| Disallowed (%) | 0.00 | 0.00 | 0.00 |

**Supplementary Table 3.** Cryo-EM data collection and validation statistics.

| **Data collection and processing** |  |  |
|  | **DNA-free Mgs1 (EMD-83362)** | **Mgs1-G4 p/T DNA in the presence of ADP (EMD-83363)** |
|---|---|---|
| Camera | Falcon 4i | Falcon 4i |
| Magnification (nominal) | x105,000 | x105,000 |
| Voltage (kV) | 300 | 300 |
| Number of micrographs | 5,535 | 2,525 |
| Electron exposure (e-/Å<sup>2</sup>) | 60 | 60 |
| Number of frames collected | 60 | 60 |
| Energy filter slit width (eV) | 10 | 10 |
| Defocus range (μm) | -0.8 to -2.4 | -0.8 to -2.4 |
| Pixel size (Å) | 1.228 | 1.228 |
| Symmetry imposed | C1 | C1 |
| Initial particle images (no.) | 8,472,283 | 4,250,904 |
| Final particle images (no.) | 127,666 | 193,978 |
| Map resolution (Å) (masked) | 3.59 | 3.69 |
| FSC threshold | 0.143 | 0.143 |
| Map sharpening B factor (Å<sup>2</sup>) | 114.5 | 130.4 |
| Final EM map | EMD-83362 | EMD-83363 |

## SUPPLEMENTARY METHODS

### Cryo-EM data processing

#### Processing of Mgs1-G4-1-nt DNA-ATPγS cryo-EM data

For Mgs1 in complex with G4 1-nt DNA, a total of 3,010 raw micrographs were preprocessed by Patch Motion Correction and Patch CTF Estimation, followed by manual curation. Particle picking was carried out by the Blob Picker, and 4,678,275 particles were extracted with 4x binning. The particle set was subjected to three rounds of 2D classification, which filtered the dataset down to 1,654,998 particles. These particles were subjected to Ab-initio Reconstruction followed by Heterogeneous Refinement. A total of 986,036 particles yielding a 3D reconstruction with distinct features were isolated and subsequently re-extracted without binning. The re-extracted particles underwent a single round of 2D classification, resulting in a final particle set of 940,270 particles. An Ab-initio Reconstruction and subsequent Non-uniform Refinement with this final particle set generated a 3D reconstruction at 3.13 Å resolution. To improve the map quality, Local Motion Correction, Local CTF Refinement, and Global CTF Refinement were performed. The final Non-uniform Refinement resulted in a final 3D map of Mgs1 in complex with G4 1-nt DNA at a resolution of 2.78 Å, calculated on the gold-standard FSC cut-off criterion of 0.143. Map sharpening and local resolution estimation were operated identically to the Mgs1-G4 p/T DNA dataset using the calculated B-factor and the CryoSPARC Local Resolution Estimation job, respectively. The atomic model of the Mgs1-G4 1-nt DNA complex was built based on its final 3D map. The atomic structure of Mgs1-G4 p/T DNA complex was utilized as an initial model. The atomic model was fitted to the map, refined, manually adjusted, and validated using ChimeraX, Coot, and Phenix with the same overall process to the Mgs1-G4 p/T DNA complex.

#### Processing of Mgs1-G4-4-nt DNA-ATPγS cryo-EM data

For Mgs1 in complex with G4 4-nt DNA, 2,002 micrographs from a total of 8,293 raw micrographs were processed first to generate templates for particle picking. These 2,002 micrographs were preprocessed using Patch Motion Correction and Patch CTF Estimation, followed by manual curation for the micrographs. Initial particle picking using Blob Picker yielded 397,790 particles with 4x binning. Two rounds of 2D classification were performed, generating a particle set of 52,961 particles. A subsequent Template Picker job followed by another two rounds of 2D classification yielded 59,764 particles. These particles were subjected to Ab-initio Reconstruction and Heterogeneous Refinement to select 40,370 particles, which were re-extracted without binning for a single round of 2D classification. A further round of Ab-initio Reconstruction and Heterogeneous Refinement generated a subset of 38,180 particles. Non-uniform Refinement resulted in a 3D map at 4.06 Å resolution which was utilized to create 2D templates for Template Picker job of the remaining 6,291 micrographs from the center of the holes. These 6,291 micrographs were processed in identical processes generating a final set of 513,015 particles and 3D reconstruction at a resolution of 3.19 Å (FSC = 0.143). Following Local Motion Correction, Local CTF Refinement and Global FTC Refienement improved the map quality to a final resolution of 2.88 Å (FSC = 0.143). Map sharpening and local resolution estimation were operated identically to the Mgs1-G4 p/T DNA dataset using the calculated B-factor and the CryoSPARC Local Resolution Estimation job, respectively. The atomic model of the Mgs1-G4 4-nt DNA complex was built based on the final 3D map using AlphaFold3 prediction models of the Mgs1 AAA+ large domain, small domain and collar domain, and duplex DNA structure as initial models. The atomic model was fitted into the map, refined, manually adjusted, and validated using ChimeraX, Coot, and Phenix with the same overall process to the Mgs1-G4 p/T DNA complex.

#### Processing of Mgs1-ATPγS cryo-EM data

For DNA-free Mgs1 in the presence of ATPγS, a total of 5,535 micrographs were collected and preprocessed by Patch Motion Correction and Patch CTF Estimation, followed by manual curation to remove poor exposures. Initial particle picking was carried out by the Blob Picker and the selected particles were extracted with 4x binning, resulting in an initial particle set of 8,472,283 particles. The particle set was subjected to three rounds of 2D classification, which narrowed the dataset down to 466,059 particles. These particles were then utilized as templates for a Template Picker, generating new set of 5,712,980 particles with 4x binning. This particle set was filtered through four rounds of 2D classification, resulting in 670,820 particles. These particles were subjected to Ab-initio Reconstruction followed by Heterogeneous Refinement to select 391,018 particles which yielded a 3D reconstruction with distinct structural features. These selected particles were then re-extracted without binning, and a single round of 2D classification generated a set of 335,538 particles. This particle set was subjected to another round of Ab-initio Reconstruction and Heterogeneous Refinement, sorting the particles into eight 3D classes, from which five classes collectively containing 223,222 particles was selected. To further improve the structural homogeneity, these 223,222 particles underwent an additional iterative round of Ab-initio Reconstruction and Heterogeneous Refinement, isolating a final set of 127,666 particles. A Non-uniform Refinement generated a 3D reconstruction at 3.58 Å resolution. To improve the final map quality, Local Motion Correction, Local CTF Refinement, and Global CTF Refinement were performed. These final refinements resulted in a final 3D map of DNA-free Mgs1 at an overall resolution of 3.59 Å, calculated based on the gold-standard FSC cut-off criterion of 0.143. Map sharpening and local resolution estimation were operated identically to the Mgs1-DNA complex datasets. The tetrameric ring of collar domains extracted from the atomic model of the Mgs1-G4 p/T DNA complex was manually fitted into the final 3D map of DNA-free Mgs1 using ChimeraX.

#### Processing of Mgs1-ADP cryo-EM data

For Mgs1-G4 p/T DNA in the presence of ADP, a total of 2,525 micrographs were collected and preprocessed by Patch Motion Correction and Patch CTF Estimation, followed by manual curation. Initial particle picking via Blob Picker yielded an initial dataset of 4,250,904 particles after extraction with 4x binning. The dataset was subjected to four rounds of 2D classification, filtering the subset to 444,009 particles. These particles underwent Ab-initio Reconstruction and Heterogeneous Refinement to isolate a 3D class containing 140,341 particles. To maximize particle picks, this 3D class was utilized to create templates for a Template Picker operation, which generated a total of 1,688,205 particles with 4x binning. This particle set was filtered through two rounds of 2D classification and subsequently re-extracted without binning, narrowing the dataset to 437,067 particles. A single round of 2D classification further refined the dataset to 334,313 particles, which were then subjected to another round of Ab-initio Reconstruction and Heterogeneous Refinement, resulting in a final set of 193,978 particles. A Non-uniform Refinement generated a 3D reconstruction at a resolution of 3.72 Å. To improve the final map quality, Local Motion Correction, Local CTF Refinement, and Global CTF Refinement were performed. These final refinements resulted in a final 3D map of Mgs1-G4 p/T DNA in the presence of ADP at an overall resolution of 3.69 Å, calculated based on the gold-standard FSC cut-off criterion of 0.143. Map sharpening and local resolution estimation were operated identically to the dataset of Mgs1-G4 p/T DNA complex in the presence of ATPγS. The tetrameric ring of collar domains, duplex region of G4 p/T DNA, AAA+ large domain, and AAA+ small domain extracted from the atomic model of the Mgs1-G4 p/T DNA complex in the presence of ATPγS were manually fitted into the final 3D map of Mgs1-G4 p/T DNA complex in the presence of ADP using ChimeraX.

### Magnetic tweezers

#### DNA construct design

A heterobifunctional DNA tether was designed for single-molecule magnetic-tweezers measurements. From the surface to the force probe, the construct consisted of a PEGylated glass surface containing biotin-PEG, NeutrAvidin, a 510-bp double-stranded DNA handle labeled with multiple biotins, a poly(dT)15 linker, a G-quadruplex-forming sequence or non-G4 control sequence with an adjacent duplex junction, a 1,417-bp double-stranded DNA handle carrying a terminal azide modification, and a DBCO-functionalized magnetic bead. The handle labeled with multiple biotins was tethered to the NeutrAvidin-coated surface through biotin-NeutrAvidin interactions, whereas the terminally azide-modified handle was covalently coupled to the DBCO-functionalized magnetic bead via strain-promoted azide-alkyne cycloaddition (SPAAC).

The G4-forming motif in the top strand was 5’-TGAGGGTGGGTAGGGTGGG-3’. A non-G4 control top strand contained a disrupted G-rich sequence in place of the G4 motif. The oligonucleotides were synthesized by BIONICS Co., Ltd. (Seoul, Republic of Korea).

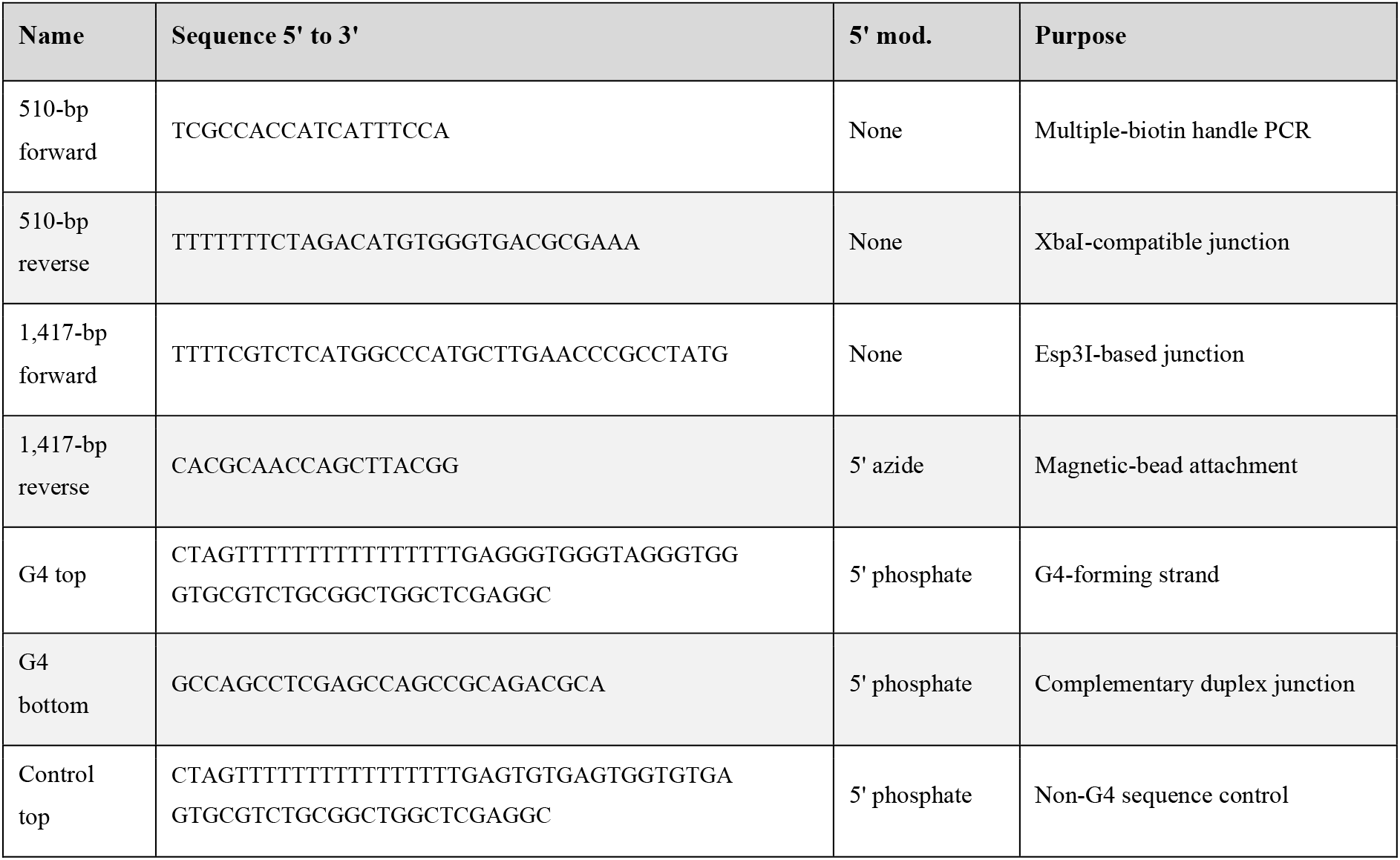

All primer and oligonucleotide sequences listed above were verified against the original order records. The azide-modified primer, G4 top strand, G4 bottom strand, and non-G4 control top strand were HPLC purified; the remaining PCR primers were purified using the supplier’s HAP grade.

#### Preparation of DNA handles

The 510-bp handle labeled with multiple biotins and the 1,417-bp azide-modified handle were amplified by PCR from lambda DNA (dam−/dcm−; Thermo Scientific, catalog no. SD0021) using nTaq (Mg2+ Plus) DNA polymerase. The 1,417-bp azide-modified handle was generated using primers adapted from a previously described c-MYC G4 magnetic-tweezers construct, with minor modifications (You et al.). Lambda DNA was added to each PCR reaction at a final concentration of 1.25 ng/µL. For the 1,417-bp azide-modified handle, each of 34 amplification cycles comprised denaturation at 94 °C for 30 s, annealing at 54 °C for 40 s, and extension at 72 °C for 1 min 40 s. The 510-bp biotin-labeled handle was amplified using the same 34-cycle denaturation and annealing steps, but the extension step at 72 °C was shortened to 40 s. Biotin-16-dUTP supplied as a 1 mM solution (Roche, distributed by Sigma-Aldrich; catalog no. 11093070910) was diluted 25-fold in the 510-bp-handle PCR mixture, yielding a final Biotin-16-dUTP concentration of 40 µM. Following amplification, PCR products were purified using a LaboPass PCR Purification Kit (Cosmo Genetech, Republic of Korea).

#### Annealing of G4 oligonucleotides

The HPLC-purified G4-forming top strand or non-G4 control top strand was annealed to the same complementary bottom strand. Except for the top-strand sequence, the G4 and non-G4 control oligonucleotide cassettes were prepared identically. The top and bottom strands were prepared as 100-µM stocks in annealing buffer containing 10 mM Tris-HCl (pH 8.0) and 50 mM NaCl and mixed at a molar ratio of 1.2:1.0 in a total volume of 20-40 µL. Each mixture was heated at 95 °C for 5 min, passively cooled to room temperature, and incubated overnight. Annealed samples were stored at −20 °C. Formation of the G4 structure was assessed by circular dichroism spectroscopy.

#### Enzymatic digestion and DNA ligation

The 510-bp handle labeled with multiple biotins was digested with XbaI (New England Biolabs, catalog no. R0145S; 20,000 U/mL; 3,000 U supplied) and treated with recombinant shrimp alkaline phosphatase (rSAP; New England Biolabs) to suppress handle self-ligation. The 1,417-bp azide-modified handle was digested with Esp3I (New England Biolabs, catalog no. R0734L; 1,500 U supplied). Restriction digestion and phosphatase treatment were performed according to the manufacturer’s standard recommended protocols, using 2.5 U of restriction enzyme per microgram of DNA. Digestion was performed at 37 °C for approximately 1-2 h, with minor variation among preparations. Both XbaI and Esp3I reactions were heat-inactivated at 65 °C for 20 min and subsequently purified using a LaboPass PCR Purification Kit.

The final tether was assembled through three sequential ligation steps. Because the 1,417-bp azide-modified handle contained an internal Esp3I recognition site, Esp3I digestion generated two handle fragments. Following removal or inactivation of Esp3I, these fragments were first re-ligated to reconstruct the full-length azide handle. Separately, the handle labeled with multiple biotins and the annealed G4 or non-G4 control oligonucleotide cassette were ligated at a 1:20 molar ratio. The resulting intermediate was then ligated with the reconstructed azide handle at a 1:1 molar ratio to generate the complete DNA tether. Ligation reactions were performed at room temperature for at least 1 h using T4 DNA ligase (New England Biolabs, catalog no. M0202M; 100,000 U supplied) at 2 U/ng DNA according to the manufacturer’s standard recommended protocol. The amount of DNA varied among preparations while maintaining the stated enzyme-to-DNA ratio.

After each T4-ligase treatment, the reaction was heat-inactivated at 65 °C for 10 min and purified using a LaboPass PCR Purification Kit. For all G4-containing intermediates and final tether products, NaCl was added during the final elution so that the recovered sample contained at least 100 mM NaCl.

#### Flow-cell preparation and tether assembly

A flow cell was assembled using PEGylated glass containing biotin-PEG. The chamber was passivated with 100 µL of 1% (w/v) BSA at 100 µL/min and incubated for at least 10 min. The chamber was washed with 200 µL of wash buffer containing 25 mM HEPES (pH 7.5) and 100 mM NaCl at 100 µL/min. NeutrAvidin Protein (50 µL, 200 nM; Thermo Fisher Scientific, catalog no. 31000) was then introduced at 30 µL/min and incubated for at least 10 min.

After washing with 400 µL of wash buffer at 100 µL/min, 50 µL of approximately 10 pM DNA tether was introduced at 30 µL/min and incubated for at least 10 min. The chamber was subsequently washed with 100 µL of wash buffer. Streptavidin-coated polystyrene particles (SVP-30-5, Spherotech; 3.0-3.4 µm, supplied at 0.5% w/v) were used as surface-bound reference beads. DBCO-functionalized Dynabeads M-270 Epoxy particles (catalog no. 14301, Thermo Fisher Scientific; nominal diameter, 2.8 µm) were used as magnetic beads. Reference beads were introduced in a 50-µL volume at 30 µL/min and incubated for at least 10 min. The chamber was then washed with 200 µL of wash buffer at 100 µL/min. Magnetic beads were subsequently introduced in a 50-µL volume at 30 µL/min and incubated for at least 10 min.

Tethers were mechanically preconditioned by increasing the force to approximately 45 pN for 1-2 s to remove weakly or nonspecifically attached beads. Surviving tethered beads were returned to low force, and the chamber was washed with 100 µL of wash buffer at 25 µL/min. The buffer was then exchanged with 100 µL of experiment buffer containing 25 mM HEPES (pH 7.5), 100 mM NaCl, 2 mM MgCl2, 59.5 nM protocatechuate 3,4-dioxygenase (PCD; catalog no. P8279-25UN), and 2.5 mM protocatechuic acid (PCA; catalog no. 37580-25G-F) at 25 µL/min.

Dynabeads M-270 Epoxy were functionalized with DBCO-NH2 through epoxy-amine coupling and washed into P100 phosphate buffer (prepared from NaH2PO4 and Na2HPO4; pH 7.4) before use.

#### Magnetic-tweezers instrumentation and force calibration

Magnetic-tweezers measurements were performed at 100 Hz using a custom-built instrument in the Shon laboratory. The setup was identical to the magnetic-tweezers platform described by Park et al. (Nature Communications 17, 1128, 2026; DOI: 10.1038/s41467-025-67888-x). Candidate single-molecule tethers were screened by rotating the magnets and monitoring the lateral bead trajectory. Beads exhibiting a well-defined circular trajectory were retained, whereas irregular or constrained trajectories indicative of multiple attachments were excluded. The tether was then subjected to a force ramp, and only molecules showing the expected DNA-like force-extension behavior were retained. Tethers displaying substantial deviations from the expected worm-like-chain response were excluded as probable multiple or aberrant attachments.

#### Protein and nucleotide conditions for magnetic tweezers measurements

Mgs1 wild-type protein was used at a final concentration of 1 µM in the primary comparisons. ATP, ATPγS, or ADP was added at a final concentration of 2 mM for the corresponding nucleotide conditions. For each experimental series, Free G4 was measured first, followed by protein-only and then protein-plus-nucleotide conditions in the same flow cell. Before use, protein solutions were centrifuged at approximately 15,000 × g for 10 min, and the supernatant was used to reduce the contribution of aggregates. Protein-containing samples were injected in an approximately 50-µL volume at 25 µL/min.

No separate post-injection incubation period was imposed. After protein or nucleotide injection, approximately three force-ramp cycles were performed before force-jump acquisition. These ramp measurements served as an operational preparation interval rather than a deliberately timed equilibration step.

#### Force-ramp measurements

For force-ramp measurements, data were acquired at 100 Hz while the force was increased from approximately 0.5 to 30 pN at 1 pN/s and subsequently decreased to 0.5 pN at the same rate. The tether was then held at 0.5 pN for 30 s to allow G4 refolding before the next cycle. Both the force-increasing and force-decreasing branches were retained for display, whereas unfolding-transition detection was performed on the force-increasing branch. Extension was referenced to the value measured near 5 pN for display of the representative force-extension curve.

#### Force-jump measurements

Each force-jump cycle began with a 30-s hold at 0.5 pN to allow G4 refolding. The force was then increased to 5 pN to establish the pre-jump reference extension, followed by a 15-s hold at 20 pN to monitor G4 unfolding. On the laboratory instrument, the LabVIEW control interface indicated that the transition from 0.5 to 5 pN required approximately 0.3 s and that the subsequent transition from 5 to 20 pN required approximately 0.2 s. The force was subsequently returned to 0.5 pN, and the cycle was repeated. Data were acquired at 100 Hz. The 5-pN dwell was 2 s for the WT-plus-ATP experimental dates and 5 s for the ATPγS and ADP cohorts.

#### Data preprocessing and quality control

Raw bead-tracking, motor-position, and calibration files were analyzed in MATLAB R2024b. Sample-bead z position was referenced to a surface-bound reference bead and multiplied by a refractive-index correction factor of 0.878. Lateral coordinates were converted using 80 nm per pixel. Bead-geometry correction was applied before transition analysis. For force-jump analysis, the corrected extension trace was filtered using a centered five-frame moving median, corresponding to 0.05 s at 100 Hz. This temporal median filter was not applied during force-ramp transition detection.

Experimental single-tether screening and automated analysis QC were treated as separate stages. The automated criteria were applied without using the final protein or nucleotide effect to adjust thresholds. For force-jump analysis, cycles that could not be classified reliably were retained in audit tables as Others rather than being silently deleted.

#### Force-ramp transition analysis

Force-ramp cycles were segmented using the 0.5 ± 0.1-pN low-force plateaus. A valid cycle contained at least 200 frames and reached at least 25 pN. The pulling branch was required to contain at least 80 frames, at least 95% finite measurements, a monotonic-force fraction of at least 0.90, a linear force-time fit with R² of at least 0.995, a maximum deviation from the linear ramp of no more than 1 pN, and trace noise of no more than 4 nm.

Candidate unfolding transitions were searched between 7 and 30 pN using 10-frame pre- and post-event windows separated by a two-frame guard. Positive extension changes in the 4–12-nm range were evaluated as candidate transitions and subjected to persistence and artifact screening. Dip-and-recovery events, nonpersistent excursions, downward transitions during pulling, multiple canonical transitions, and bidirectional transition patterns were excluded by prespecified artifact screens. Worm-like-chain (WLC) curves shown with a representative trace were used only as descriptive model overlays.

#### Force-jump state classification

Force-jump cycles were identified using a 5 ± 0.15-pN baseline and a 20 ± 1.0-pN high-force plateau lasting 15 ± 1 s. The 5-pN reference height was calculated from the final 0.30 s of the baseline after excluding 0.05 s adjacent to the force switch, and the initial 20-pN height was calculated from the first 0.30 s after the corresponding 0.05-s guard.

Within the 20-pN plateau, transition candidates were evaluated using 0.10-s pre- and post-event means separated by a 0.02-s guard. A direct unfolding event required exactly one positive canonical transition with a final 0.30-s anchor-window step between 6 and 11 nm that satisfied the persistence and endpoint criteria. A cycle with an accepted direct event was classified as Unfolding. For cycles eligible for height-based classification, the initial extension change from 5 to 20 pN was compared with reference responses representing F-to-F, U-to-U, and F-to-U pathways. References were constructed from the median initial extension changes and transition amplitudes of eligible unfolding-associated traces. The relative contribution of released ssDNA at 5 and 20 pN was estimated using a WLC model with a persistence length of 0.75 nm. Reference calibration could include locally valid transition anchors that were not counted as accepted direct unfolding events. Same-file references were preferred. When unavailable, eligible neighboring references within the same date, condition, and bead index were considered under the prescribed result-index distance limit. Height assignments required a distance of no more than 2.5 nm from the nearest reference and a margin of at least 0.75 nm over the second-nearest reference. F-to-F matches were classified as Folded, whereas U-to-U and height-inferred F-to-U matches were classified as Unfolded. Cycles without an admissible reference or an unambiguous height match were assigned to Others.

The Unfolded class comprised two types: U-to-U cycles, in which the molecule was already unfolded at 5 pN and remained unfolded at 20 pN, and height-inferred F-to-U cycles, in which unfolding was inferred to have occurred during the force-switch or guard interval before the stable 20-pN observation window. Both types were included in the Unfolded class used for the main analysis.

The primary analysis used the locked v4.24 classification profile. For each condition and date, the pre-observation Unfolded fraction was calculated as N(Unfolded)/[N(Folded) + N(Unfolding) + N(Unfolded)]. Classification coverage was calculated as the same denominator divided by the number of extracted valid cycles. Date-level fractions were retained as the independent observations; cycles obtained from the same tether or date were treated as repeated technical observations rather than independent biological replicates.

#### Statistical analysis

For the force-jump experiments, condition-level pre-observation Unfolded fractions were calculated separately for each experimental date. Summary values are reported as the mean ± standard deviation (SD) across independent dates, and individual date-level values are displayed wherever possible. Each nucleotide cohort comprised three independent experiments performed on separate dates.

For the primary summary, dates with whole-date classification coverage greater than 60% were included. Dates below this threshold and all Others cycles remained available in the audit tables. Transition-force and transition-step distributions were summarized using the mean, standard deviation, median, interquartile range, total transition count, tether count, and date count. No cycle-level test was used to treat repeated cycles from a single tether as independent biological replicates.

#### Data and code availability

Raw magnetic-tweezers data, processed source tables underlying the figures, and MATLAB analysis code will be deposited in a public research-data repository upon publication. The code package includes the run scripts, fixed analysis configuration, cycle-level audit tables, figure source tables, and a machine-readable record of analysis parameters. The software environment was MATLAB R2024b with the Statistics and Machine Learning Toolbox.

